# Synergy between CGG Repeat RNA and RAN translation drives FXTAS pathogenesis through Protein Kinase R

**DOI:** 10.64898/2026.12.21.775919

**Authors:** Samantha J. Grudzien, M. Rebecca Glineburg, Nurun Nahar Borna, Rayyan Khan, Dominic DeBiasi, Sinem Ovunc, Amy Krans, Peter K. Todd

**Author notes:** Direct correspondence to Peter Todd, MD, PhD, 4005 BSRB, 109 Zina Pitcher Place Ann Arbor, MI 48109-2200.

## Abstract

Fragile X-associated tremor/ataxia syndrome (FXTAS) is a late-onset neurodegenerative disorder caused by transcribed CGG repeat expansions in the 5′ untranslated region of *FMR1*. Both CGG repeat RNA and repeat-associated non-AUG (RAN) translation of the polyglycine-containing protein FMRpolyG are implicated in FXTAS pathogenesis, but how these processes interact to drive neurodegeneration remains unclear. To define their relative contributions, we performed behavioral, histological, biochemical, and transcriptomic analyses in mice expressing AAV-delivered *FMR1* repeats in sequence contexts that separated repeat RNA elicited toxicity from FMRpolyG-associated effects. RAN translation-competent CGG repeats induced FXTAS-like phenotypes, including FMRpolyG- and p62-positive intranuclear inclusions, gliosis, microglial activation, motor impairment, and Purkinje cell loss. In contrast, neither CGG repeat RNA engineered to reduce FMRpolyG production nor FMRpolyG expressed independently of repeat RNA recapitulated these neuroinflammatory, behavioral, or neurodegenerative phenotypes. Mechanistically, deletion or inhibition of protein kinase R (PKR) reduced CGG repeat-induced stress signaling and RAN translation in cellular models and attenuated behavioral, inflammatory, and inclusion pathology in FXTAS model mice. These findings support a model whereby PKR-dependent stress activation by CGG repeat RNA enhances RAN translation and downstream neurodegeneration and identifies PKR as a potential therapeutic target for FXTAS.

## INTRODUCTION

Instability and expansion of short tandem repeats (STRs), composed of 1–6 bp motifs repeated in tandem (*1*, *2*), cause more than 60 inherited neurological disorders. Many of these diseases are fatal and the vast majority lack effective treatments (*2*). CGG-repeat expansions are an increasingly recognized pathogenic repeat class, with now more than 20 disorders linked to expanded or polymorphic CGG-repeat loci (*3*). The first CGG expansion associated with disease was identified in the 5′ untranslated region of *FMR1*, where repeat length determines distinct disease outcomes (*4*, *5*). Full-mutation alleles greater than 200 CGG repeats are typically methylated, silencing *FMR1* and causing Fragile X Syndrome (FXS) (*5*). In contrast, “premutation” alleles (between 55–200 CGG repeats) remain transcriptionally active and confer risk for Fragile X-associated Tremor/ataxia Syndrome (FXTAS) (*4–6*): a late-onset neurodegenerative disorder characterized by intention tremor, gait ataxia, parkinsonism, and cognitive decline (*6*). The neuropathological hallmark of FXTAS include the presence of widespread ubiquitin- and p62-positive intranuclear inclusions in neurons and astrocytes. However, FXTAS brains at autopsy also exhibit widespread reactive gliosis, white matter pathology, and neuronal loss, including Purkinje cell degeneration (*7–9*).

Premutation *FMR1* alleles exhibit enhanced transcription of expanded CGG-repeat-containing mRNA with a modest reduction in production of the main fragile X gene protein, FMRP (*10–12*). Two non-mutually exclusive mechanisms are currently proposed in relation to FXTAS pathogenesis (*2*, *13–15*). Expanded CGG-repeat RNA can bind to and sequester RNA-binding proteins and form higher-order RNA structures, including phase-separated droplets and G-quadruplexes (*13*, *16–19*) that collectively interfere with cellular processes, include cellular stress cascades. CGG-repeat RNA also undergoes Repeat Associated Non-AUG initiated (RAN) translation, producing repeat-encoded proteins without use of an AUG start codon (*20–22*). The predominant RAN product observed in FXTAS is a polyglycine-containing protein, FMRpolyG, that is generated predominantly through use of a near-cognate codon initiation upstream of the repeat and which accumulates within inclusions in FXTAS patient tissues and in model systems (*21–23*).

A challenge in defining the relative contributions of these two disease mechanisms is that CGG-repeat models produce expanded repeat RNA and RAN-translated proteins from the same transcript, making it difficult to distinguish the effects of the RNA, FMRpolyG, or their interaction (*2*, *13–15*, *21*). This distinction is important because CGG RNA structures can interact with FMRpolyG, suggesting cooperative toxicity, while FMRpolyG can also promote aggregation and toxicity independent of the CGG RNA hairpin in cellular models (*13*, *24*). In other repeat-expansion disorders, expression of individual RAN products independent of repeat-containing RNAs has helped define protein-specific toxicity (*25*). Thus, models that separate RAN-competent CGG repeats, CGG repeat RNA with reduced FMRpolyG production, and FMRpolyG expressed independently of repeat RNA are needed to define their relative contributions to FXTAS pathogenesis.

The cellular pathways that regulate CGG repeat-induced RAN translation remain incompletely defined (*2*, *15*, *25*). The integrated stress response (ISR) is a potential regulator, as ISR activation enhances RAN translation of CGG repeats and is linked to stress granule dynamics in neurodegeneration. (*25–27*). Protein kinase R (PKR), encoded by *EIF2AK2*, is a double-stranded RNA-activated kinase that phosphorylates eIF2α and activates ISR signaling (*28*, *29*). Given that expanded CGG-repeat RNA forms higher-order structures, including RNA hairpins, G-quadruplexes, and phase-separated assemblies, PKR could provide a mechanistic link between structured CGG RNA, stress signaling, and RAN translation (*13*, *19*, *30–32*).

Here, we used adeno-associated virus (AAV)-delivered *FMR1* CGG repeat constructs to separate the contributions of CGG repeat RNA and FMRpolyG to FXTAS-like pathology in vivo. RAN-competent CGG repeats induced motor impairment, intranuclear inclusions, gliosis, transcriptomic dysregulation, and neurodegeneration, whereas CGG repeat RNA with reduced FMRpolyG production or FMRpolyG expressed independent of repetitive CGG RNA failed to fully recapitulate these phenotypes. Transcriptomic analysis suggest that each component (repeat RNA and FMRpolyG) contribute differentially to pathogenic features elicited by *FMR1* CGG repeats – with a shared activation of inflammation and cellular stress dependent cascades. Consistent with this, we identify PKR as a modifier of CGG repeat-RNA induced stress signaling and RAN translational efficiency, with PKR loss attenuating behavioral deficits, inclusion pathology, and gliosis in FXTAS model mice. These findings support a model whereby CGG repeat RNA engages PKR-dependent stress signaling, enhances FMRpolyG production, and contributes a feed-forward pathogenic process in FXTAS.

## RESULTS

### Ectopically expressed CGG repeats induce early FXTAS relevant phenotypes in mice

To establish a mouse model for fragile X-associated tremor/ataxia syndrome (FXTAS), we designed an adeno-associated virus (AAV) construct containing the human *FMR1* 5′ untranslated region (UTR) with 100 CGG repeats in a sequence context predicted to support RAN translation of FMRpolyG (*21*, *22*)(Fig. 1A). The construct included a carboxy-terminal triple epitope tag with distinct epitopes in each potential reading frame to detect repeat-associated translation (*21*, *22*)(Fig. 1A). As a control, we designed an additional AAV expressing the triple-tag sequence in isolation (Fig. 1A). AAVs were delivered by stereotaxic intracerebroventricular (ICV) injection between postnatal day 0 and 1 (P0–P1) (*33*)(Fig. 1B).

**Figure 1.**
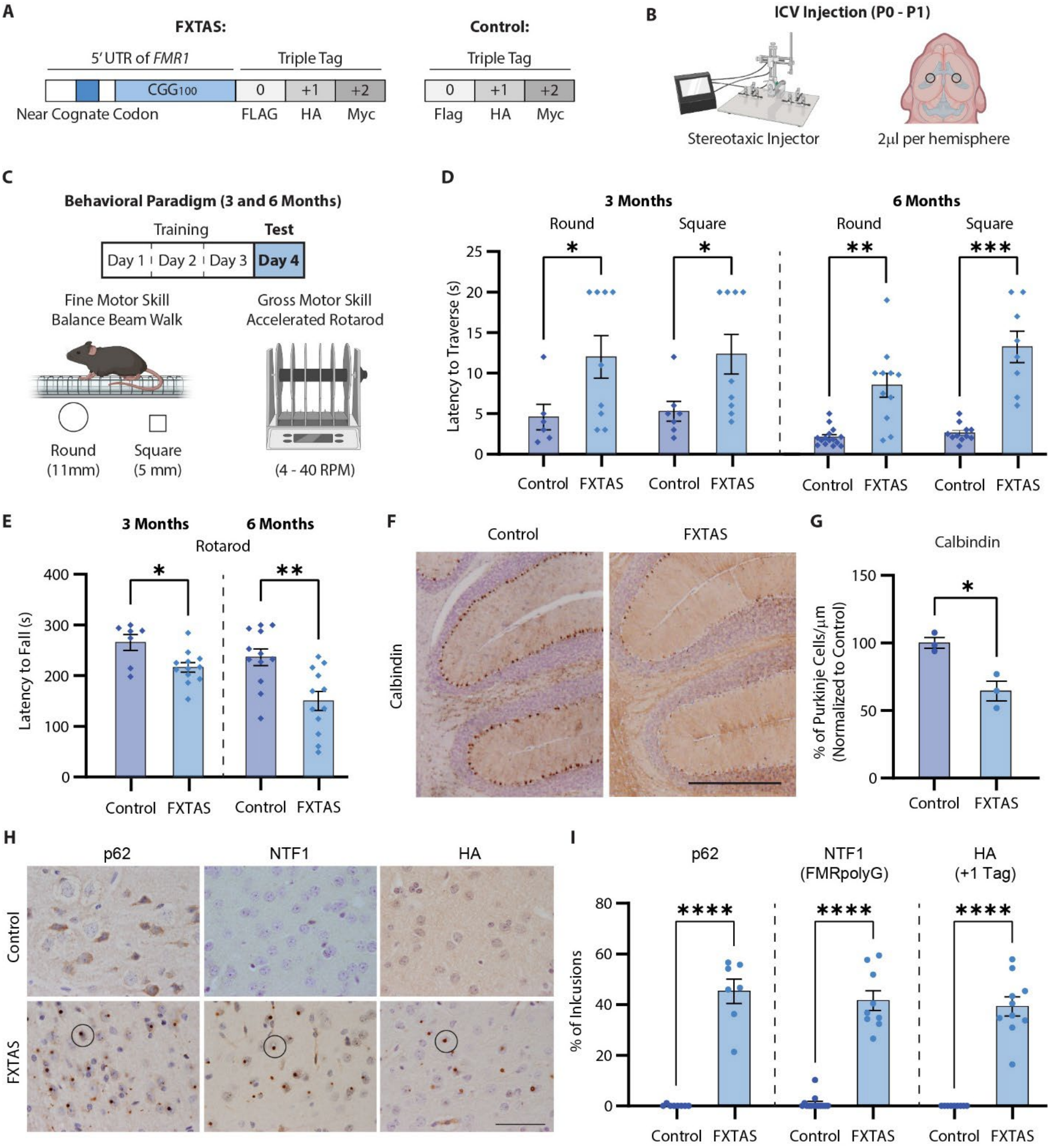
Ectopic expression of CGG repeats induces FXTAS-relevant behavioral and pathological phenotypes. **(A)** Schematic of AAV constructs used to model FXTAS. The FXTAS construct contains the 5′ untranslated region of human *FMR1* with CGG_100_, followed by a triple tag sequence in the 0, +1, and +2 reading frames. The control construct contains the triple tag sequence alone. **(B)** Schematic of neonatal intracerebroventricular injection paradigm. **(C)** Behavioral testing paradigm. **(D)** Quantification of latency to traverse round (11mm) or square (5mm) balance beams at 3 and 6 months of age. At 3 months, round beam: Control, n = 6; FXTAS, n = 9; square beam: Control, n = 7; FXTAS, n = 9. At 6 months, round beam: Control, n = 15; FXTAS, n = 11; square beam: Control, n = 11; FXTAS, n = 8. At 3 months, Control, n = 7; FXTAS, n = 12. At 6 months, Control, n = 12; FXTAS, n = 12. **(F)** Representative calbindin immunohistochemistry in cerebellum and quantification of Purkinje cells normalized to control. Scale bar, 500 μm. **(G)** Representative cortical immunohistochemistry for p62, NTF1/FMRpolyG, and HA-tagged protein. **(I)** Quantification of inclusion-positive cells. Scale bar, 50 μm. p62: Control, n = 12; FXTAS, n = 11. NTF1: Control, n = 11; FXTAS, n = 9. HA: Control, n = 9; FXTAS, n = 10. Statistical analysis was performed using unpaired Welch’s t test. Data are presented as mean ± SEM. Each point represents one biological replicate. *p < 0.05, **p < 0.01, ***p < 0.001, ****p < 0.0001.

FXTAS patients have prominent problems with balance and gait (*6*). We therefore assessed gait related motor phenotypes in our AAV FXTAS mouse model using a narrow beam walk and rotarod assay at three and six months of age (Fig. 1C). By 3 months of age, FXTAS mice transversed the beam more slowly than control injected mice (Fig. 1D) and this difference was more pronounced by 6 months, by which time control mice transversed the beam five times faster than the FXTAS mice. We observed similar deficits in FXTAS mice on the rotarod; at 3 months, control mice stayed on the rotarod 20% more than FXTAS mice, and at 6 months of age, this difference in performance increased to 60% times longer (Fig. 1E).

We next assessed pathological features typically observed in FXTAS patients (*7*, *8*). In the cerebellum at 6 months, FXTAS mice showed a 35% reduction in Purkinje cells compared to control mice (Fig. 1F and G). In the cortex, FXTAS mice exhibited abundant p62-positive inclusions and FMRpolyG-positive inclusions detected with NTF1, an antibody recognizing the N-terminal region of FMRpolyG (*23*) (Fig. 1H). Quantification showed that 44% of cortical cells contained p62-positive inclusions and 41% contained NTF1-positive inclusions in FXTAS mice (Fig. 1I). Immunohistochemistry (IHC) with HA antibody in the +1-reading frame further confirmed that the inclusion burden contained FMRpolyG (Fig. 1I). We also observed a similar significant inclusion burden in the hippocampus and cerebellum, including in Purkinje cells (Supplemental Fig. 1).

FXTAS patients exhibit widespread white matter abnormalities, reactive gliosis, and microglial activation (*9*). Consistent with these features, cortical immunofluorescence for glial fibrillary acidic protein (GFAP), a marker of astrocytes/reactive astrogliosis, and ionized calcium-binding adapter molecule 1 (IBA1), a marker of microglia, revealed increased gliosis and microglial activation in FXTAS mice compared with control mice (Fig. 2A). Quantification confirmed that FXTAS mice had increased GFAP-positive astrocytes and a 2-fold increase in IBA1-positive microglia relative to controls (Fig. 2B). Thus, this new AAV-based FXTAS model exhibits early behavioral deficits, inclusion pathology, Purkinje cell loss, and inflammatory gliosis, mirroring key clinical and neuropathological features of FXTAS and aligning with prior transgenic FXTAS models(*6–8*, *14*).

**Figure 2.**
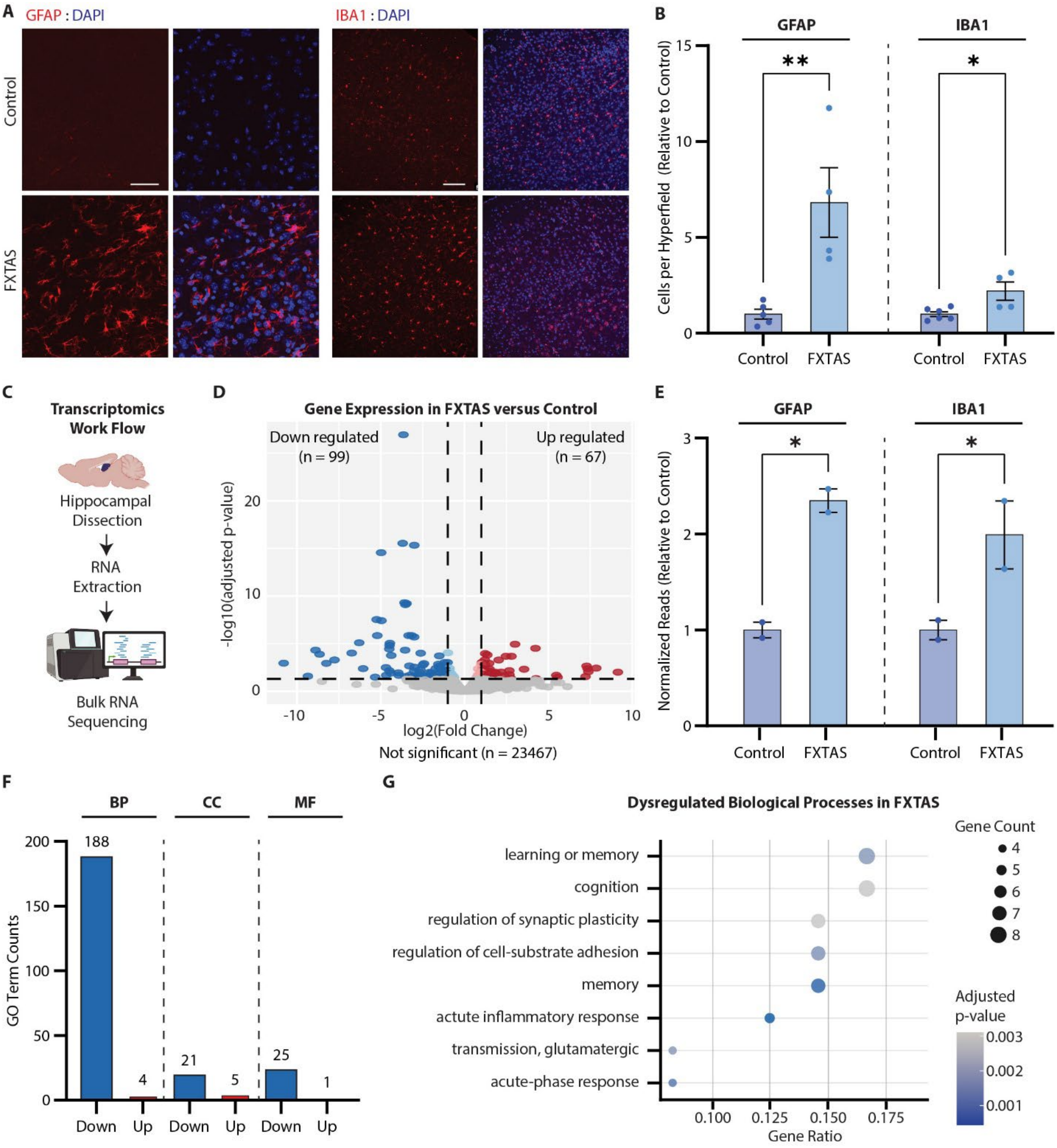
FXTAS mice exhibit inflammatory gliosis and transcriptomic changes. **(A)** Representative cortical immunofluorescence for GFAP and IBA1 in Control and FXTAS mice at 6 months of age. Nuclei are labeled with DAPI. Scale bars, 10 μm for GFAP and 50 μm for IBA1. **(B)** Quantification of GFAP-positive and IBA1-positive cells per high-power field in cortex, normalized to control. GFAP: Control, n = 5; FXTAS, n = 4. IBA1: Control, n = 6; FXTAS, n = 4. Statistical analysis was performed using ordinary one-way ANOVA with Tukey’s multiple comparisons test. **(C)** Schematic of transcriptomic workflow. **(D)** Volcano plot of differentially expressed genes in FXTAS mice compared with controls. DEGs were defined using adjusted p < 0.05 and |log2FC| > 1. **(E)** Normalized RNA-seq reads for GFAP and IBA1 in hippocampal tissue from Control and FXTAS mice (n=2 each). Reads were normalized through DESeq2. Statistical analysis was performed using Šídák’s multiple comparisons test. GFAP: adjusted p = 0.0171; IBA1/Aif1: adjusted p = 0.0476. **(F)** GO-term classification of differentially expressed genes in FXTAS mice compared with controls. GO terms were grouped into biological process (BP), cellular component (CC), and molecular function (MF). Downregulated GO terms included 188 BP, 21 CC, and 25 MF terms. Upregulated GO terms included 4 BP, 5 CC, and 1 MF terms. GO analysis was performed using clusterProfiler and enrichplot, with significance defined as adjusted p < 0.05. **(G)** Dot plot of selected dysregulated biological processes in FXTAS mice. Dot size indicates gene count, and color indicates adjusted p-value. Data are presented as mean ± SEM. Each point represents one biological replicate. *p < 0.05, **p < 0.01. For RNA-seq and GO analyses, adjusted p-values were calculated using multiple-testing correction.

### FXTAS mice exhibit transcriptomic changes linked to translation and synaptic dysfunction

To define cellular pathways altered by ectopic CGG repeat expression, we performed paired-end RNA sequencing (RNA-Seq) on total RNA extracted from the hippocampus of 6-month-old FXTAS and control mice (Fig. 2C). Differentially expressed genes (DEGs) were identified using an adjusted p-value cutoff of p < 0.05 and an absolute log2 fold-change cutoff of greater than 1. FXTAS mice showed 99 downregulated and 67 upregulated DEGs compared with control mice (Fig. 2D). Among these genes, *Gfap* and *Aif1*, which encodes IBA1, were increased in FXTAS mice, consistent with the gliosis observed histologically (Fig. 2E). To further characterize transcriptomic changes, we performed gene ontology (GO) analysis across biological process (BP), cellular component (CC), and molecular function (MF) categories. This analysis identified 245 downregulated and 12 upregulated GO terms (Supplemental Fig. 2). Because BP terms accounted for most downregulated GO changes, we focused on this category and found that the most dysregulated processes in FXTAS mice were related to inflammation, learning/memory, and synaptic transmission (Fig. 2F-G).

### Neither FMRpolyG nor CGG repeat RNA expression in isolation elicits FXTAS phenotypes

To dissect the relative contributions of repeat RNA and FMRpolyG to FXTAS-relevant phenotypes, we generated two additional AAV constructs (Fig. 3A). The first construct, referred to as CGG RNA, expresses 100 CGG repeats with a mutation in the *FMR1* 5′ UTR that introduces a stop codon 5′ to the repeat, thereby markedly reducing FMRpolyG production (*21*, *22*, *34*). The second construct, referred to as Scrambled FMRpolyG, expresses FMRpolyG using an AUG start codon with a codon-scrambled, nonrepetitive sequence, allowing FMRpolyG production independent of repetitive CGG RNA (*24*, *34*). Mice were injected using the same neonatal ICV paradigm described above and were assessed for behavioral and pathological phenotypes. Importantly, viral transgene expression was similar across all four groups (Supplemental Fig. 3).

**Figure 3.**
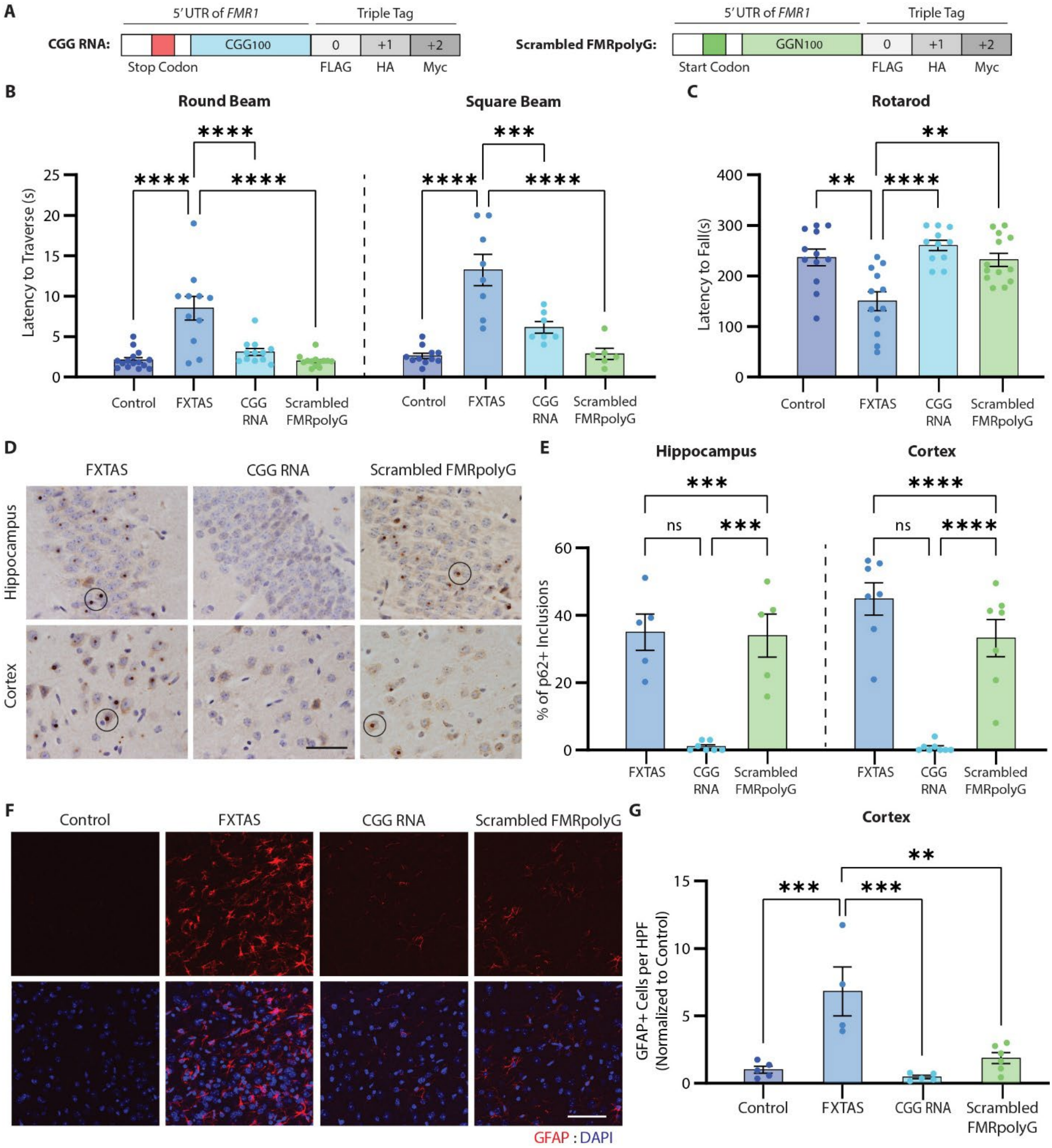
CGG repeat RNA or FMRpolyG in isolation fail to recapitulate disease relevant phenotypes. **(A)** Schematic of AAV constructs expressing CGG RNA or Scrambled FMRpolyG. The CGG RNA constructs contain the FMR1 5′ UTR with CGG_100_, a stop codon upstream of the repeat, and the triple tag sequence. The Scrambled FMRpolyG construct contains a start codon and codon-scrambled GGN_100_ sequence encoding FMRpolyG without the repetitive CGG RNA sequence, followed by the triple tag sequence. **(B)** Quantification of latency to traverse the round and square beam at 6 months of age. Round beam: Control, n = 15; FXTAS, n = 11; CGG RNA, n = 12; Scrambled FMRpolyG, n = 13. Square beam: Control, n = 11; FXTAS, n = 8; CGG RNA, n = 7; Scrambled FMRpolyG, n = 6. **(C)** Rotarod performance at 6 months of age. Control, n = 12; FXTAS, n = 12; CGG RNA, n = 11; Scrambled FMRpolyG, n = 13. **(D)** Representative p62 immunohistochemistry in cortex and hippocampus at 6-months. **(E)** quantification of p62-positive inclusions in hippocampus and cortex at 6 months of age. Scale bar, 40 μm. Hippocampus: FXTAS, n = 5; CGG RNA, n = 7; Scrambled FMRpolyG, n = 5. Cortex: FXTAS, n = 7; CGG RNA, n = 8; Scrambled FMRpolyG, n = 7. **(F)** Representative GFAP immunofluorescence. **(G)** quantification of GFAP-positive cells per high-power field in cortex at 6 months of age, normalized to control. Scale bar, 60 μm. Control, n = 5; FXTAS, n = 4; CGG RNA, n = 5; Scrambled FMRpolyG, n = 6. Statistical analysis was performed using ordinary one-way ANOVA with Tukey’s multiple comparisons test. Data are presented as mean ± SEM. Each point represents one biological replicate. ns, not significant; **p < 0.01, ***p < 0.001, ****p < 0.0001.

In behavioral assays, neither CGG RNA nor Scrambled FMRpolyG alone fully recapitulated the motor impairment observed in FXTAS mice. On the round beam, CGG RNA and Scrambled FMRpolyG mice traversed the beam faster than FXTAS mice, with mean latencies of 3.1 s and 2.0 s, respectively, compared with 8.5 s in FXTAS (Fig. 3B). This pattern was also observed on the square beam, where CGG RNA and Scrambled FMRpolyG mice had shorter latencies than FXTAS mice (p = 0.0005 and p < 0.0001 vs. FXTAS). Rotarod testing showed a similar separation: CGG RNA and Scrambled FMRpolyG mice remained on the rotarod longer than FXTAS mice (260.2 s and 232.1 s vs. 150.2 s, respectively (Fig. 3C). These results suggest that neither CGG RNA nor FMRpolyG alone is sufficient to drive the robust motor impairment observed in FXTAS mice.

We next assessed whether CGG RNA or FMRpolyG was sufficient to drive inclusion formation. P62-positive inclusion burden was reproduced by Scrambled FMRpolyG but not by CGG RNA. In the hippocampus, Scrambled FMRpolyG mice showed a p62-positive inclusion burden similar to FXTAS mice (34.0% vs. 35.0%), whereas CGG RNA mice showed markedly fewer p62-positive cells (1.0%, Fig. 3D). The same pattern was observed in cortex, where Scrambled FMRpolyG mice again showed p62-positive inclusions that were not significantly different from FXTAS mice, while CGG RNA mice showed minimal p62-positive inclusion burden. Consistent with these p62 findings and the expected reading-frame specificity of the constructs, NTF1 immunostaining confirmed FMRpolyG-positive inclusions in FXTAS and Scrambled FMRpolyG mice, with minimal staining in Control and CGG RNA mice (Supplemental Fig. 4A). Epitope-tag staining further confirmed that polyR and polyA inclusions were negligible or absent in FXTAS mice (Supplemental Fig. 5), indicating that these alternative reading-frame products are unlikely to be major contributors to inclusion pathology in this model. Together, these data indicate that FMRpolyG expression is sufficient to drive inclusion formation, whereas CGG RNA alone is not.

We next determined whether the inclusion-forming capacity of Scrambled FMRpolyG was accompanied by inflammatory gliosis. In contrast to FXTAS mice, CGG RNA and Scrambled FMRpolyG mice showed substantially less gliosis, with 0.5-fold and 1.9-fold increases compared to controls, respectively - compared with a 6.8-fold increase in FXTAS mice (Fig. 3E). IBA1 immunostaining showed a similar pattern, with CGG RNA and Scrambled FMRpolyG mice remaining near control levels, whereas FXTAS mice showed increased cortical IBA1-positive cells (Supplemental Fig. 3B). These data suggest that the RAN-competent FXTAS construct, rather than CGG RNA or FMRpolyG alone, is required to induce robust inflammatory gliosis. Together, these findings separate the pathological consequences of CGG RNA and FMRpolyG expression in vivo. FMRpolyG is sufficient for inclusion formation, but the RAN-competent CGG repeat context is required to produce the full behavioral impairment and inflammatory gliosis observed in FXTAS mice.

### Repeat CGG RNA and Scrambled FMRpolyG induce distinct transcriptomic signatures

To determine whether CGG RNA and Scrambled FMRpolyG produce distinct molecular signatures, we performed bulk RNA-seq on hippocampal tissue from 6-month-old Control, FXTAS, CGG RNA, and Scrambled FMRpolyG mice. Using the same differential-expression criteria described for FXTAS mice, CGG RNA mice showed 80 DEGs compared with control mice, including 64 downregulated and 16 upregulated genes (Fig. 4A, Supplemental Fig. 6). Scrambled FMRpolyG mice showed a larger number of transcriptional changes, with 165 DEGs, including 109 downregulated and 56 upregulated genes Supplemental Fig. 7-8). We next compared the DEG profiles from CGG RNA and Scrambled FMRpolyG mice with the FXTAS transcriptional signature (Supplemental Fig. 9-11). This analysis identified 38 DEGs shared across FXTAS, CGG RNA, and Scrambled FMRpolyG mice, suggesting that both CGG RNA and FMRpolyG contribute to a subset of the transcriptional changes observed in the full FXTAS model. In addition, FXTAS and Scrambled FMRpolyG mice shared 42 DEGs that were not altered in CGG RNA mice, whereas FXTAS and CGG RNA mice shared 15 DEGs that were not altered in Scrambled FMRpolyG mice. CGG RNA and Scrambled FMRpolyG shared 3 DEGs independent of the FXTAS group. FXTAS mice also had 71 unique DEGs, CGG RNA mice had 24 unique DEGs, and Scrambled FMRpolyG mice had 82 unique DEGs (Fig. 4A). Together, these data indicate that CGG RNA and Scrambled FMRpolyG each contribute to the FXTAS-associated transcriptomic landscape, with Scrambled FMRpolyG showing greater overlap with the FXTAS DEG profile.

**Figure 4.**
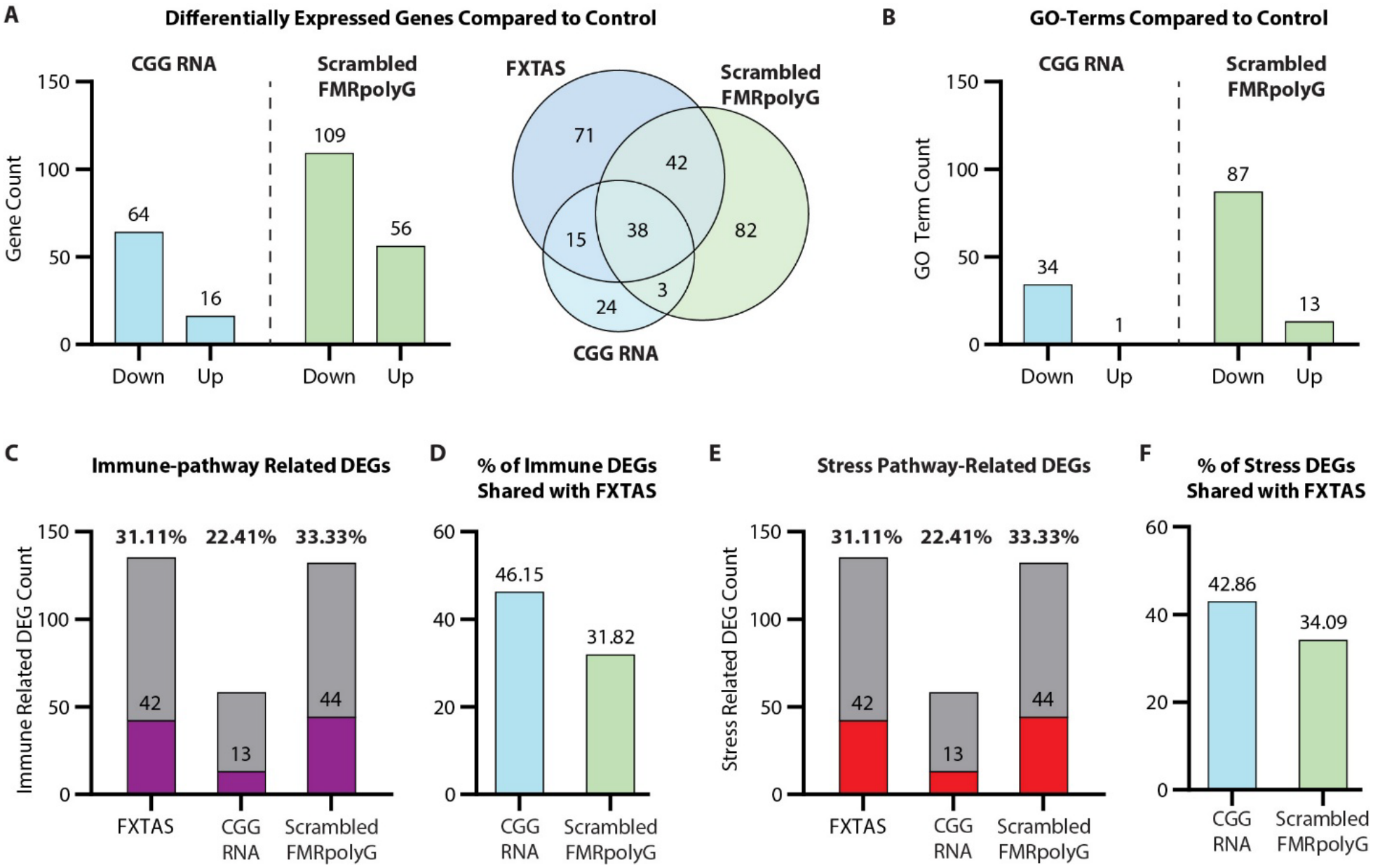
CGG RNA and Scrambled FMRpolyG produce distinct transcriptomic changes. **(A)** Differentially expressed genes (DEGs) identified in CGG RNA and Scrambled FMRpolyG mice compared with control mice. Left: Bar graph of DEGs. Right: Venn diagram of DEGs. DEGs were defined using an adjusted p-value cutoff of p < 0.05 and |log2FC| >= 1. **(B)** Gene ontology (GO) analysis of DEGs in CGG RNA and Scrambled FMRpolyG mice compared with controls. Significance defined as adjusted p < 0.05. **(C)** Immune-pathway-related DEGs in FXTAS, CGG RNA, and Scrambled FMRpolyG mice. Stacked bars show immune-pathway-related DEGs relative to the number of DEGs that met cutoff and had an Entrez ID. **(D)** Changes in CGG RNA and Scrambled FMRpolyG mice shared with FXTAS mice. **(E)** Stress-pathway-related DEGs in FXTAS, CGG RNA, and Scrambled FMRpolyG mice. Stacked bars show stress-pathway-related DEGs relative to the number of DEGs that met cutoff and had an Entrez ID. **(F)** Changes in CGG RNA and Scrambled FMRpolyG mice shared with FXTAS mice. RNA-seq was performed on hippocampal tissue from 6-month-old mice, with n = 2 biological replicates per group. Adjusted p-values were calculated using multiple-testing correction within the differential expression and GO enrichment pipelines.

We next performed GO analysis using clusterProfiler and enrichplot, with significance defined as adjusted p < 0.05 (*35*). CGG RNA mice showed 35 dysregulated GO terms, including 34 downregulated and 1 upregulated term (Fig. 4B, Supplemental Fig. 6). Scrambled FMRpolyG mice showed broader GO-term dysregulation, with 100 dysregulated GO terms, including 87 downregulated and 13 upregulated terms (Supplemental Fig. 7-8). We then focused on GO terms shared between FXTAS and Scrambled FMRpolyG mice. Among overlapping upregulated GO terms, several were related to translation and ribosomal biology, including translation at synapses and ribosomal constituents (Supplemental Fig 11). These shared GO terms were distributed across biological processes (BP), cellular components (CC), and molecular function (MF) categories, suggesting that FMRpolyG expression contributes to translational and ribosome-associated pathway changes observed in FXTAS mice.

Given the pathological evidence for neuroinflammation and stress signaling as important pathways in our FXTAS model mouse and in FXTAS patients, we specifically inquired about shared or distinct transcriptomic signatures for these two pathways in our mice using DEGs with a specifically associated Entrez IDs. Immune-pathway-related DEGs accounted for 31.11% of Entrez ID-mapped DEGs in FXTAS mice, 22.41% in CGG RNA mice, and 33.33% in Scrambled FMRpolyG mice (Fig. 4C). Among immune-related DEGs, 46.15% of those identified in CGG RNA mice and 31.82% of those identified in Scrambled FMRpolyG mice overlapped with FXTAS mice (Fig. 4D). Stress-pathway-related DEGs showed a similar distribution, accounting for 31.11% of Entrez ID-mapped DEGs in FXTAS mice, 22.41% in CGG RNA mice, and 33.33% in Scrambled FMRpolyG mice (Fig. 4E). Of these stress-related DEGs, 42.86% in CGG RNA mice and 34.09% in Scrambled FMRpolyG mice were shared with FXTAS mice (Fig. 4F).

### CGG repeat RNA activates PKR and promotes stress granule formation

The integrated stress response (ISR) links stress kinase activation to eIF2α phosphorylation, reduced canonical translation, stress granule (SG) formation, and altered noncanonical translation outputs (*26*, *27*, *29*). In the ISR, four stress-responsive kinases converge on eIF2α phosphorylation: protein kinase R (PKR), general control nonderepressible 2 (GCN2), heme-regulated inhibitor (HRI), and protein kinase R-like endoplasmic reticulum kinase (PERK) (*29*, *36–39*) (Fig. 5A). We previously established that expression of CGG or GGGGCC repeats in both HEK293 and mouse embryonic fibroblasts (MEFs) cells is sufficient to induce SG formation (*26*), although we did not directly assess which kinase(s) were responsible; therefore, we asked which eIF2α kinase contributes to CGG repeat-associated SG formation. To test this, we expressed the +1CGG reporter (Fig. 5B) in wild-type (WT) MEFs or MEFs that lacked individual eIF2α kinases, and visualized SG formation via Ras GTPase-activating protein-binding protein (G3BP) (Fig. 5C). PKR-deficient MEFs showed the largest reduction in the percentage of +1CGG-expressing cells containing G3BP-positive SGs, having 4.4x fewer SGs than with WT cells. (Fig. 5D).

**Figure 5.**
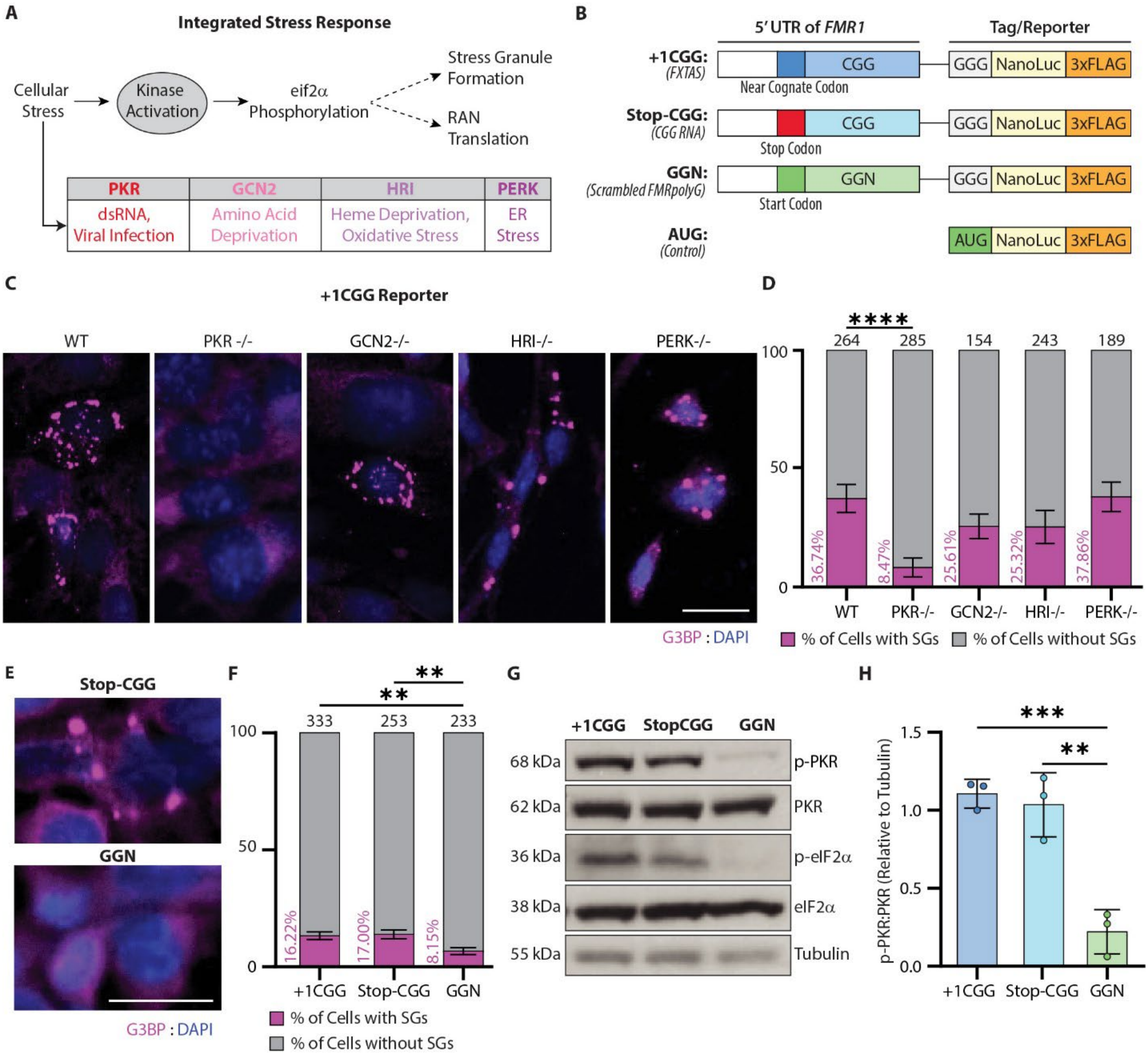
CGG repeat RNA activates PKR and promotes stress granule formation. **(A)** Schematic of Nanoluciferase (NanoLuc)/3xFLAG reporter constructs used to distinguish CGG repeat RNA- and FMRpolyG-associated effects. **(B)** Schematic overview of cellular stress signaling through eIF2α phosphorylation. **(C)** Representative immunofluorescence images of G3BP-positive stress granules in WT and PKR-deficient mouse embryonic fibroblast (MEFs) expressing the +1CGG reporter. Scale bar, 100 μm. **(D)** Quantification of G3BP-positive stress granules in WT, PKR-/-, GCN2-/-, HRI-/-, and PERK-/- cells. **(E)** Representative immunofluorescence images of G3BP-positive stress granules in HEK293Ts expressing +1CGG, Stop-CGG, or GGN reporters coexpressed with dsRed (channel not shown). Scale bar, 100 μm. **(F)** Quantification shows the percentage of dsRED-expressing cells containing G3BP-positive stress granules. **(G)** Representative immunoblots for phosphorylated PKR, total PKR, phosphorylated eIF2α, total eIF2α, and α-tubulin in HEK293Ts expressing +1CGG, Stop-CGG, or GGN reporters. **(H)** Quantification shows phosphorylated PKR relative to total PKR. Statistical analysis was performed using Brown–Forsythe and Welch ANOVA with Dunnett’s T3 multiple comparisons test. Data are presented as mean ± SEM (D,E) and ± SD (G). *p < 0.05, **p < 0.01, ***p < 0.001, ****p < 0.0001.

In theory, both CGG repeat RNA and FMRpolyG could activate the ISR through different kinase cascades. CGG repeat RNA forms hairpin structures in vitro that could mimic double-stranded RNA and viral infection (*28*). FMRpolyG forms aggregates and impairs the ubiquitin proteasome system which activates ER Stress and PERK(*40*). To be consistent with our prior published work(*41*, *42*), we kept the original construct names, “Stop-CGG” and “GGN”; the mouse correlates being the CGG RNA and Scrambled FMRpolyG mouse, respectively. To assess the selective impact of repeat RNA and FMRpolyG on SG induction, we used a different plasmid (PLL) that contained a separate ORF that expressed dsRED to allow us to track SG formation in transduced cells. In HEK293 cells, expression of either the +1CGG or Stop-CGG reporters exhibited roughly equivalent SG induction, but the GGN reporter had significantly less induction of SG formation compared to +1CGG and Stop-CGG (Fig. 5F). Consistent with this, we observed enhanced phosphorylation of PKR in the +1CGG and Stop-CGG cells compared to GGN cells (Fig. 5G - H). This selective induction correlated with eIF2α phosphorylation. Together, these findings support a model whereby CGG repeat RNA activates PKR to promote ISR-dependent SG formation.

### Loss or suppression of PKR reduces CGG RAN translation

Activation of the integrated stress response enhances repeat-associated non-AUG translation (*25*, *26*, *28*, *29*). We therefore tested whether PKR modulates RAN translation from CGG repeats. We first used a series of established NanoLuc *FMR1* CGG RAN translation reporters in MEFs with or without an N-terminal PKR deletion (*43*, *44*). In this model, loss of PKR was established through homologous recombination the replaced the ATG, translation start site, with an upstream mouse sequence (UMS) that promotes transcription termination with a polyadenylation (polyA) signal (Fig. 6A). For RAN translation of FMRpolyG (+1 CGG reading frame), mutation of PKR significantly reduced NanoLuc activity compared with WT cells (Fig. 6B). As an orthogonal measure of whether PKR activity impacts the efficiency of RAN translation, we inhibited PKR using a PKR inhibitor, adenovirus virus-associated RNA I (VAI) (Fig. 6A) (*45–47*). In HEK293T cells with or without VAI expression, we measured +1 CGG NanoLuc activity (Fig. 6B). VAI expression strongly reduced +1CGG NanoLuc reporter activity compared with VAI− controls (p < 0.0001). In contrast, AUG-driven NanoLuc activity was not significantly altered by PKR deletion or VAI expression (Fig. 6C).

**Figure 6.**
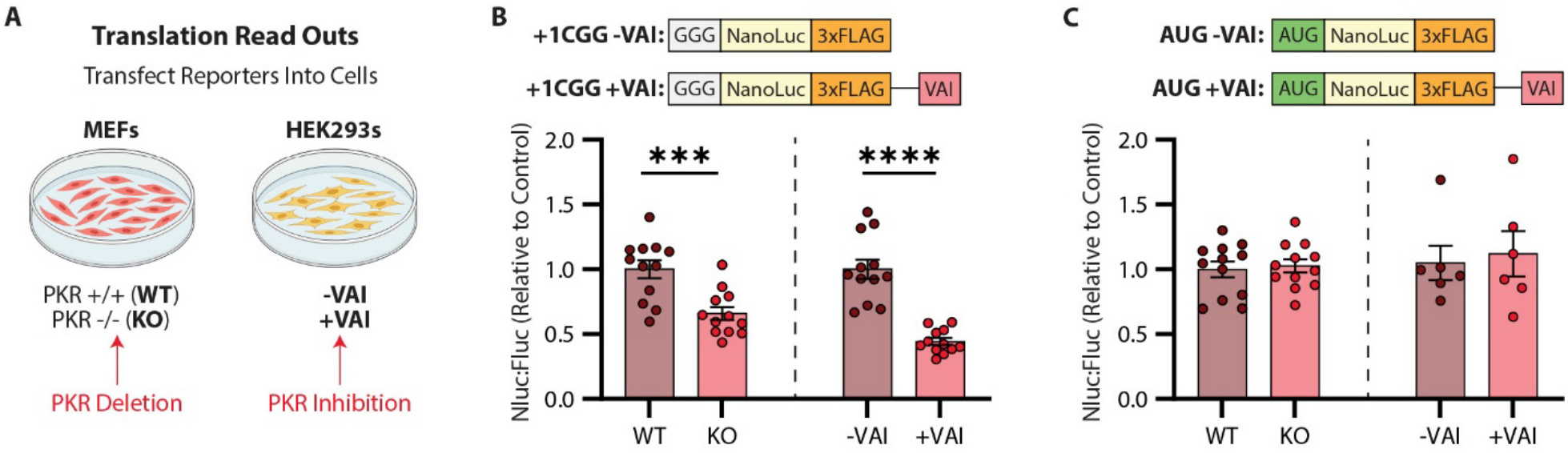
Loss of PKR reduces CGG RAN translation. **(A)** Schematic of translation reporter assays used to assess the effect of PKR loss in MEFs or inhibition in 293Ts on reporter expression. **(B)** Nanoluciferase (Nluc) /Firefly luciferase (Fluc) reporter activity from the +1CGG reporter in WT and PKR knockout cells, and in VAI− and VAI+ conditions. WT, n = 12; PKR KO, n = 12; VAI−, n = 12; VAI+, n = 12. **(C)** Luciferase reporter activity from the AUG control reporter in WT and PKR knockout cells, and in VAI− and VAI+ conditions. WT, n = 12; PKR KO, n = 12; VAI−, n = 6; VAI+, n = 6. Reporter activity is shown as Nluc: Fluc signal normalized to the corresponding control condition. Statistical analysis was performed using unpaired Welch’s t test. Data are presented as mean ± SEM. Each point represents one independent experiment. ns, not significant; *p < 0.05, **p < 0.01, ***p < 0.001, ****p < 0.0001.

### PKR deletion mitigates FXTAS-associated phenotypes *in vivo*

Our findings in cell-based models motivated us to assess the impact of PKR loss on FXTAS relevant phenotypes in vivo. We utilized our neonatal ICV paradigm to inject FXTAS AAV (Fig. 1A – C) into mice that had wild-type (WT) PKR or had PKR knocked out (KO) (*44*). KO was achieved via disruption and replacement of the ATG start site with a upstream mouse sequence (UMS) to prevent transcription – the same PKR deletion strategy from which the PKR MEFs used in our cell based assays were derived (*44*, *48*) (Fig. 7A). Loss of PKR improved motor performance on the rotarod at 3-months (p = 0.0045) and 6-months (p = 0.0217) in FXTAS mice (Fig. 7B). No impact on behavior was observed in PKR KO mice that were injected with the control AAV (Fig. 7C), which suggests that improvements in the FXTAS mouse behavior were not due to a baseline motor advantage. We next assessed whether loss of PKR impacted the pathological features observed in FXTAS mice. Loss of PKR was associated with reduced inclusion burden in both the hippocampus (Fig. 7D-E) and cortex in FXTAS mice (Fig. 7F). PKR KO mouse injected with FXTAS AAV further exhibited reduced astrogliosis compared to controls (Fig. 7G-H). Together, these results suggest that loss of PKR can reduce the burden of both behavioral and pathogenic phenotypes observed in FXTAS mice.

**Figure 7.**
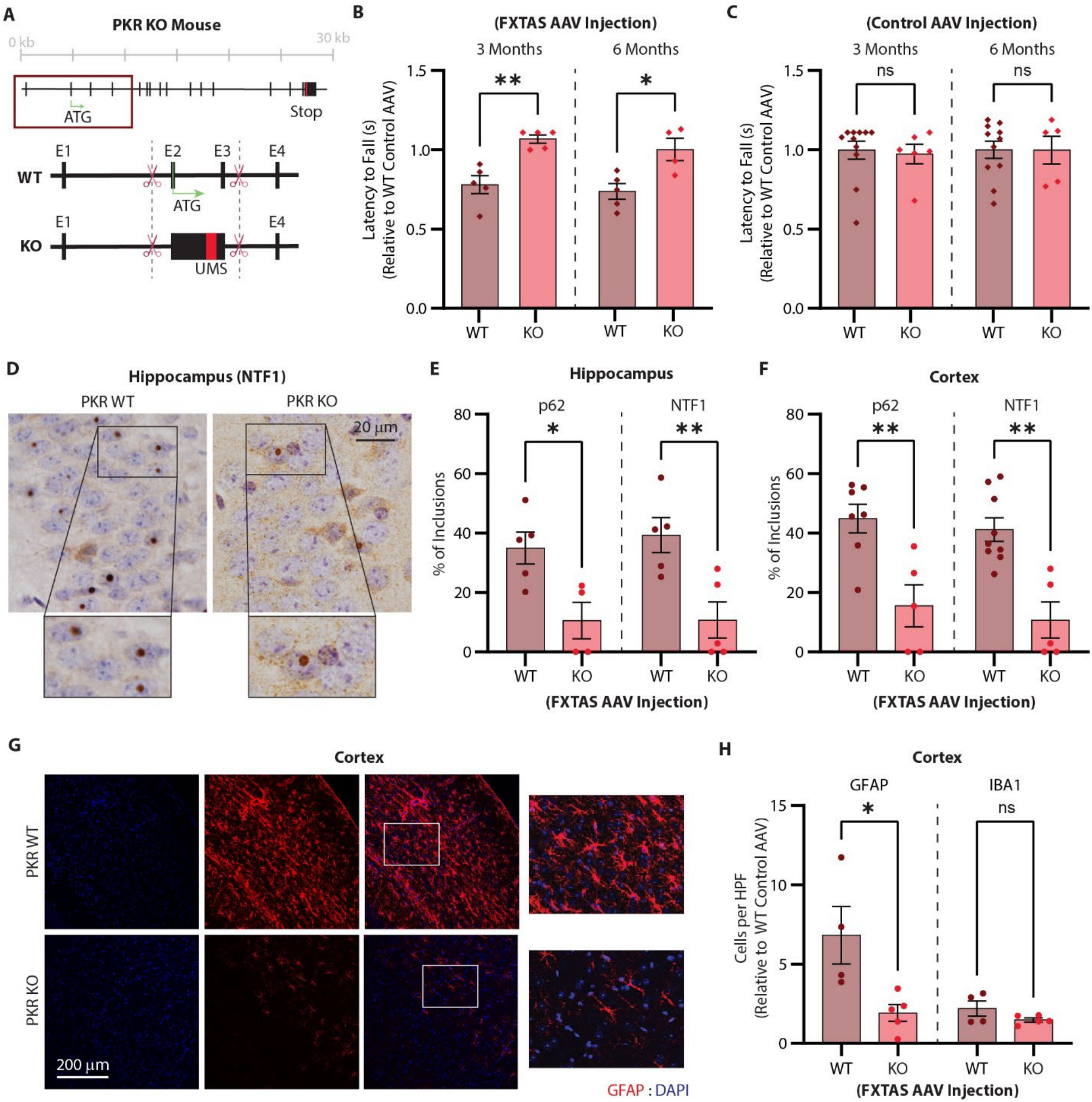
PKR deletion mitigates FXTAS-associated phenotypes in vivo. **(A)** Schematic of the PKR WT allele and KO allele in the mouse model chromosome 17. **(B)** Rotarod performance of FXTAS AAV-injected PKR WT and PKR KO mice at 3 and 6 months of age. At 3 months, PKR WT, n = 5; PKR KO, n = 5. At 6 months, PKR WT, n = 5; PKR KO, n = 4. **(C)** Rotarod performance of control AAV-injected PKR WT and PKR KO mice at 3 and 6 months of age. At 3 months, PKR WT, n = 11; PKR KO, n = 6. At 6 months, PKR WT, n = 11; PKR KO, n = 5. **(D)** Representative NTF1 immunohistochemistry in FXTAS AAV-injected PKR WT and PKR KO mice at 6 months of age in the hippocampus. Scale bar, 20 μm. **(E)** Quantification of p62- and NTF1-positive inclusions in hippocampus FXTAS AAV-injected PKR WT and PKR KO mice at 6 months of age. Hippocampal p62: PKR WT, n = 5; PKR KO, n = 4. Hippocampal NTF1: PKR WT, n = 5; PKR KO, n = 5. **(F)** Quantification of p62- and NTF1-positive inclusions in cortex of FXTAS AAV-injected PKR WT and PKR KO mice at 6 months of age. Cortical p62: PKR WT, n = 7; PKR KO, n = 5. Cortical NTF1: PKR WT, n = 9; PKR KO, n = 5. **(G)** Representative cortical GFAP immunofluorescence of GFAP-positive cells per high-power field. **(H)** Quantification of GFAP in FXTAS AAV-injected PKR WT and PKR KO mice at 6 months of age. Scale bar, 200 μm. PKR WT, n = 4; PKR KO, n = 5. Statistical analysis was performed using two-tailed (B-F) or one-tailed (H) unpaired Welch’s t test. Data are presented as mean ± SEM. Each point represents one biological replicate. ns, not significant; *p < 0.05, **p < 0.01, ***p < 0.001, ****p < 0.0001.

## DISCUSSION

Transcribed CGG repeat expansions in *FMR1* induce neurodegeneration, inclusion formation, and widespread white matter abnormalities in FXTAS patients and in model systems. Here, we used AAV-delivered *FMR1* CGG repeat constructs to define the relative contributions from CGG repeats as RNA and isolated polyglycine proteins to FXTAS-like pathology. RAN-competent CGG repeats produced motor impairment, intranuclear inclusions, inflammatory gliosis, Purkinje cell loss, and hippocampal transcriptomic dysregulation. In contrast, CGG repeat RNA with reduced FMRpolyG production and FMRpolyG expressed independently of repetitive CGG RNA each produced only partial phenotypes, indicating that the RAN-competent CGG repeat context is required for the full FXTAS-like phenotype. We further show that CGG repeat RNA activates PKR-dependent stress signaling and that PKR loss or inhibition reduces RAN translation of CGG repeats in mice, with correction of multiple pathological and behavioral phenotypes. These findings support a model in which PKR-dependent stress signaling links structured CGG repeat RNA to FMRpolyG production and neurodegeneration.

The requirement for a RAN-competent CGG repeat context suggests that CGG repeat RNA and FMRpolyG cooperate rather than act as fully independent toxic species. Expanded CGG repeat RNA forms higher-order structures, including dsRNA hairpins and G-quadruplexes and phase-separated assemblies, that can alter RNA metabolism and cellular stress responses (*13*, *19*), but it failed to induce inclusions in isolation. In contrast, scrambled FMRpolyG generated p62- and NTF1-positive intranuclear inclusions in the hippocampus and cortex, consistent with prior cellular evidence that FMRpolyG is sufficient to induce aggregation independent of the CGG RNA hairpin (*24*, *42*), but FMRpolyG failed to induce the integrated stress response in isolation. The merger of these two processes creates a cooperative model in which structured CGG repeat RNA promotes stress signaling and RAN translation, while FMRpolyG contributes to inclusion formation and downstream pathology. Moreover, FMRpolyG directly interacts with CGG RNA G-quadruplexes, providing a potential mechanism by which repeat RNA and RAN-translated protein species amplify neuronal dysfunction (*13*).

The pathogenic potential of polyG proteins extends beyond FXTAS and the central nervous system. GGC repeat expansions in several genes cause neurologic and neuromuscular disorders in which repeat-associated translation produces aggregation-prone polyG proteins, motivating their collective description as “polyG diseases” (*49*, *50*). In models of oculopharyngodistal myopathy, polyG proteins expressed independent of repetitive GGC RNA can be toxic in skeletal muscle and, to a lesser extent, brain (*51*). However, our finding that Scrambled FMRpolyG produced inclusions without the motor, inflammatory, and neurodegenerative phenotypes elicited by RAN-competent CGG repeats argues against attributing the full spectrum of repeat-associated pathology to the polyG tract alone. A potential explanation for this difference is the sequences flanking the polyG tract, which can influence protein stability, localization, solubility, and interaction partners in a tissue-dependent manner (*14*). Consistent with this, expression of polyG in isolation with no surround sequence or CGG triggered minimal brain toxicity in mice (*51*) which emphasizes the key roles of gene context and expression level on disease relevant phenotypes.

Our data identifies PKR-dependent stress signaling as a modifier of CGG repeat-associated RAN translation and toxicity in mice. These findings align with other studies linking the integrated stress response to repeat-expansion disorders. In models of *C9orf72*-associated amyotrophic lateral sclerosis (ALS) and frontotemporal dementia (FTD), activation of the ISR selectively enhances RAN translation, while inhibition of PKR mitigates disease phenotypes in vivo (*26*, *30*). However, the relationship between repeat RNA and PKR activation appears highly context dependent. For example, *C9orf72* antisense, but not sense, repeat-expanded RNA activate the PKR/eIF2α-dependent ISR, demonstrating that repeat sequence, orientation, and RNA structure can determine engagement of this pathway (*31*).

In our study, transiently expressed CGG repeat RNA in cells activates PKR and induces stress granule formation (Fig 5). However, an earlier biochemical study of *FMR1*-derived CGG repeat RNA did not detectably activate PKR in vitro, although it was processed by Dicer, consistent with the presence of double-stranded, RNA hairpin formation (*52*). The difference between our results likely reflects variations in experimental design, with our study using transient repeat expression from a plasmid compared to doxycycline-induced expression in a stable cell line derived from a different cell type. We suspect that Repeat-RNA expression in our model exceeded a threshold for PKR activation that was not reached in earlier studies. The signal we detect may also be augmented by plasmid transfection(*45–47*), despite limited PKR activation or stress granule induction by AUG-NanoLuc or GGN-repeat containing constructs in the same plasmid backbones in these same assays. Consistent with this hypothesis and prior results, we did not observe PKR activation when we expressed CGG repeats in stable cell lines. Despite this confound, our *in vivo* data in mice clearly positions PKR as a relevant factor in CGG repeat triggered neurodegeneration. Thus, even if isolated CGG RNA hairpins are not strong PKR activators in vitro, we suggest that CGG repeat RNA preferentially activates PKR under conditions that favor RNA accumulation in contexts where cellular stress is already partly activated - potentially contributing to the requirement for both repeat RNA and FMRpolyG to elicit neurodegeneration.

The in vivo PKR deletion experiments extend these reporter findings to disease-relevant phenotypes. PKR loss improved motor performance and reduced p62- and NTF1-positive inclusion burden and cortical GFAP staining in mice (Fig. 7). These effects suggest that PKR-dependent signaling contributes to both molecular and neuropathological outcomes downstream of CGG repeat expression. These protective effects may result partly from reduced RAN translation and FMRpolyG production, although PKR also elicits influences on inflammation, cellular stress responses, and neuronal translation. PKR-driven ISR signaling regulates synaptic translation and structural plasticity in an age-dependent manner, consistent with broader evidence implicating PKR in age-related neurodegenerative processes (*53*, *54*). The ability of metformin to inhibit PKR-associated RAN translation and mitigate disease in *C9orf72*-associated ALS/FTD mice further supports the potential therapeutic relevance of this pathway across repeat-expansion disorders (*30*). However, because PKR and the ISR have central roles in antiviral defense, inflammation, and translational homeostasis, therapeutic approaches may require partial, transient, or cell-selective modulation rather than complete or chronic inhibition (*28*, *29*).

Several limitations in this study should be considered. AAV models use ectopic neonatal expression rather than endogenous expression from the native *FMR1* locus. This enabled direct construct comparisons but does not recapitulate the timing, expression level, cell-type specificity, or regulation of the human premutation allele. Unfortunately, FMR1 CGG KI mice do not reliably exhibit neurodegeneration – which limits their application for the questions posed here (*55*–*59*). In addition, each construct has inherent caveats: the CGG RNA construct reduces but does not completely eliminate FMRpolyG production (*41*), whereas Scrambled FMRpolyG uses AUG-driven expression from a nonrepetitive coding sequence that may differ not only in translation rate, but transcription rate and RNA stability given that CGG repeats favor transcription and exclude nucleosomes (*54*, *60*, *61*). To this concern, we did not observe a significant difference in AAV derived transcript counts between our disease models (Supplemental Fig. 3). Additionally, PKR deletion was global, so the cell types responsible for the protective effects remain unresolved. Finally, the transcriptomic analyses should be interpreted as hypothesis-generating given the number of biological replicates and lack of correlation to human samples.

Overall, our findings support a model in which CGG repeat RNA activates PKR-dependent stress signaling, enhancing FMRpolyG production and promoting inclusion formation, gliosis, motor impairment, and neurodegeneration. By linking repeat RNA sensing to RAN translation and downstream pathology, this work nominates PKR as a potential therapeutic target for FXTAS.

## METHODS

### Sex as a biological variable

Male and female mice were included in all experimental groups. Sex was evaluated as a biological variable, and no statistically significant sex-associated differences were detected in the behavioral or pathological outcomes within experimental groups. Therefore, data from both sexes were pooled for subsequent analyses.

### Animals

All animal procedures were approved by the University of Michigan IACUC and were performed in accordance with NIH guidelines. Mice were maintained on a 12-hour light/dark cycle with food and water available ad libitum. C57BL/6J mice of both sexes were used. Male and female mice were distributed across experimental groups as evenly as possible. When litters contained sufficient pups, animals were assigned to viral injection groups using a random number generator to determine injection order and group allocation. Mice were tested at 3 and 6 months of age, as indicated. PKR wild-type (WT)and knockout (KO) mice were generated from the previously described *Eif2ak2* targeted-disruption line (*44*). The line was maintained on a C57BL/6J background.

Genotypes were determined by PCR using the GoTaq PCR kit (Promega). Primer sequences were as follows: PKR forward, 5′-GCACCATCCAACCAATTTTC-3′; PKR reverse, 5′-AGCCTTTTATGTGGGTGCTG-3′; and Neo reverse, 5′-CAGCGCATCGCCTTCTATC-3′.

### AAV construct design and production

The adeno-associated virus (AAV) vector backbone (CTRO) was a gift from Edgardo Rodriguez Lebron (*62–64*). A triple tag cassette containing 3x FLAG, 3x HA, and 5x Myc epitope tags was generated by GeneWiz. The cassette was inserted into the AAV backbone using restriction enzymes XhoI and XbaI. FXTAS, CGG RNA, and Scrambled FMRpolyG triple tag sequences were inserted into the AAV backbone using BamHI and PspOMI restriction enzymes. DNA was submitted to the Vector Core for AAV9 production. Expression driven by a CAG promoter.

### Neonatal intracerebroventricular AAV injection

Bilateral intracerebroventricular (ICV) injections were performed as previously described (30). Briefly, 6-24 h after birth, pups were anesthetized by hypothermia and placed on a stereotaxic rig. Each pup received 2 μL per lateral ventricle of AAV at a titer of 2.6 × 10^12 vector genomes (vg)/ μL containing 0.05% trypan blue. Injections were performed using a 10-μL Hamilton syringe fitted with a 32-gauge, 0.375-inch, point-style 4 needle with a 45° bevel. Injection coordinates were measured from lambda at X = 0.8 mm and Y = 1.5 mm. For each injection, the needle was lowered to a depth of −1.5 mm and retracted to −1.2 mm before virus delivery. Virus was delivered at a fixed rate of 0.1 μL /s. After injection, pups were warmed on a heating pad before being returned to their home cage.

### Behavioral testing

All behavioral testing and analysis were performed by an experimenter blinded to experimental group. Behavioral assays were conducted at the same time of day for each cohort. Mice were tested at both 3 and 6 months of age. To minimize effects of task fatigue, mice were tested on the balance beam before the more physically demanding rotarod assay.

### Rotarod assay

Motor coordination was assessed using an accelerating rotarod (Med Associates, Inc) assay adapted from Chang et. al (*65*). Mice performed one testing session per day over a 4-day period, and each session consisted of three trials. For each trial, mice were placed on the rotarod during a 30 s pre-trial period, during which the rod reached 4 rpm. The rod then accelerated from 4 to 40 rpm over 300 s. Mice rested for 5 min between trials. Trials were stopped when the mouse fell from the rod or clung to the rod for three consecutive rotations. Latency to fall was recorded for each trial. Rotarod performance was analyzed as the average latency to fall across the three trials on day 4.

### Beam assay

Motor coordination was also assessed using a balance beam assay. The apparatus consisted of a 44-cm-long Plexiglas beam suspended 53 cm above the bench between a clear 20 × 20 cm starting platform and an enclosed 20 × 20 × 20 cm black goal box. Two beams were used: a round beam with an 11-mm diameter and a square beam with a 5-mm width. Testing was performed over 4 consecutive days. On training days 1–3, mice completed two trials on the round beam followed by two trials on the square beam. On day 4, mice completed one test trial on each beam in the same order. Mice rested for 30 s after each trial. Trials were recorded using an HC-V180K Full HD camcorder (Panasonic), and latency to traverse the beam was manually scored by an experimenter blinded to experimental group. The maximum trial duration was 20 s; mice that fell from the beam or did not complete the traversal within 20 s were assigned a latency of 20 s.

### Tissue collection and processing

Mice were transcardially perfused with phosphate-buffered saline (PBS) at 3 or 6 months of age. Brains were dissected and hemisected. One hemisphere was processed for histological analysis, and the other was flash-frozen and stored at −80°C for molecular assays.

For histology, tissue was post-fixed overnight in 4% paraformaldehyde (PFA) and then stored in 70% ethanol. Samples were submitted to the University of Michigan Orthopaedic Research Laboratories Histology Core for paraffin embedding using a Leica ASP300S tissue processor. Sagittal sections were cut at 7 μm.

### Immunohistochemistry

The following antibodies were used as specified: 1:3000 calbindin-D-28K (mouse, Sigma C9848), 1:1000 p62 (rabbit, ProteinTech 18420-1-AP), 1:200 NTF1 (rabbit, (*23*)), 1:200 HA (mouse, Biolegend 901503), 1:200 FAM98B (rabbit, ProteinTech 22251-1), 1:200 Flag (rabbit, Cell Signaling Technology 2368S), and 1:1000 Myc (sheep, LifeSpan BioSciences LS-C136227/31445).

Following deparaffinization and rehydration, antigen retrieval was performed where indicated by incubating sections in 10 mM sodium citrate buffer (pH 6.0) at 95°C for 10 min. Sections were cooled in retrieval buffer for 10 min and washed three times for 5 min in PBS. Endogenous peroxidase activity was quenched by incubation in 1% hydrogen peroxide in PBS for 30 min.

For rabbit primary antibodies, sections were washed once for 10 min in PBS and twice for 15 min in PBS containing 0.1% Triton X-100 (PBS-T). Sections were blocked for 1 h in PBS-T containing 5% normal goat serum. Primary antibodies were diluted in blocking buffer and then incubated overnight at 4°C. The following day, sections were washed twice for 15 min in PBS-T, incubated with biotinylated goat anti-rabbit secondary antibody for 1.5 h, washed twice for 15 min in PBS-T, and incubated for 1 h with avidin–biotin complex (ABC) reagent from the VECTASTAIN Elite ABC-HRP Rabbit IgG Kit (Vector Laboratories, PK-6101).

Mouse primary antibodies were detected using the M.O.M. Mouse-on-Mouse Immunodetection Kit (Vector Laboratories, BMK-2202), following the manufacturer’s protocol. The VECTASTAIN ABC-HRP standard kit (Vector Laboratories, PK-4000) was used as the detection system.

Following ABC incubation, sections were washed three times for 5 min in PBS. Signal was developed using ImmPACT DAB Peroxidase Substrate (Vector Laboratories, SK-4105), according to the manufacturer’s protocol. Development was monitored until comparable staining intensity was achieved and stopped by transferring sections to PBS buffer. Sections were subsequently washed three times for 10 min in PBS. Experimental groups being compared were processed together, and an inclusion-bearing section from an FXTAS AAV-injected mouse was included as a positive control in each staining run.

Nuclei were counterstained with Gill’s hematoxylin (Vector Laboratories, H-3401) and rinsed in tap water until the rinse was colorless. Sections were dehydrated using increasing concentrations of ethanol and then xylene. Slides were mounted with DPX mounting medium and imaged using an Olympus BX51 brightfield microscope.

### Purkinje cell quantification

Purkinje cell density was quantified in sagittal cerebellar sections stained for calbindin. Sections were selected based on clear visualization of cerebellar lobules IV–VI. Low-magnification images were acquired at 4× to identify the region of interest and overlapping 20× images were collected to capture the Purkinje cell layer throughout lobules IV–VI without counting cells more than once. Scale information was retained during image acquisition.

Images were analyzed in ImageJ. Spatial calibration was applied uniformly across images, and the length of the Purkinje cell layer was measured by tracing its contour with the segmented-line tool. Calbindin-positive Purkinje cells were manually counted along the traced region. Purkinje cell density was calculated separately for each section as the number of calbindin-positive Purkinje cells per micrometer of Purkinje cell layer. Section-level densities were averaged to obtain one value per mouse and normalized to the mean of the control group. Quantification was performed by an experimenter blinded to experimental group.

### Inclusion quantification

Inclusion burden was quantified manually in deidentified, hematoxylin-counterstained sections blinded to experimental group. Cells with ambiguous morphology, poor visualization, excessive staining, or uncertain inclusion status were excluded.

Inclusion-positive and total cells were counted using a 100× oil-immersion objective on an Olympus BX51 microscope. In the cortex, cells were sampled from three anatomically distributed regions, with at least 35 cells counted per region and similar numbers sampled across regions. At least nine cortical sections were analyzed per mouse. In the hippocampus, medial sagittal sections were analyzed beginning in the dentate gyrus and continuing through the CA3 and CA2 pyramidal layers, with at least 80 cells counted per section. Cerebellar inclusion burden was assessed in Purkinje cells beginning near the junction of lobules III and IV and extending through lobules V and VI, with at least 80 Purkinje cells counted per section. For each section, inclusion burden was calculated as:

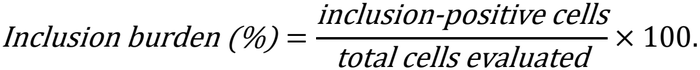

Section-level percentages were then averaged for each mouse, thereby weighing each section equally regardless of the number of cells counted. Quantification was performed separately on sections stained for p62, NTF1, and HA. FAM98B-positive inclusions were evaluated qualitatively from representative images and were not included in formal inclusion-burden quantification.

### Immunofluorescence

The following antibodies were used as specified: 1:500 GFAP (rabbit, Agilent Z033429-2) and 1:500 IBA1 (rabbit, FUJIFILM Biosciences 019-19741).

Paraffin-embedded sections were deparaffinized as described above. Sections were then washed three times for 5 min in PBS supplemented with 1 mM MgCl₂ and 0.1 mM CaCl₂ (PBS-MC). Sections were permeabilized for 30 min in PBS-MC containing 0.1% Triton X-100 (PBS-MCTx) and blocked for 1 h in PBS-MCTx containing 5% normal goat serum. Primary antibodies, were diluted in the same blocking solution and incubated with sections overnight at 4°C.

The following day, sections were washed three times for 5 min in PBS-MC and incubated for 1 h at room temperature with Alexa Fluor 555 secondary antibody (goat, Thermo Fisher A-21428) diluted 1:500 in PBS-MCTx containing 5% normal goat serum. All subsequent steps were performed protected from light. Sections were washed three times for PBS-MC, autofluorescence was reduced by incubation in 0.3% Sudan Black B in 70% ethanol and then again before mounting using ProLong Gold Antifade Mountant with DAPI (Thermo Fisher P36931), and coverslip edges were sealed with clear nail polish. Fluorescence images were acquired as Z-stacks using a Leica fluorescence microscope with a 20× objective. Maximum-intensity projections were generated and analyzed using ImageJ.

### Gliosis quantification

Cortical astrogliosis and microgliosis were assessed by immunofluorescence for GFAP and IBA1, respectively. Images were acquired using a Leica DMi8 inverted microscope with a 20× objective. Fields encompassing cortical layers I–VI were sampled sequentially from the occipital through the orbital cortex. Comparable numbers of fields with similar anatomical distributions were analyzed across mice, with at least six high-power fields (HPFs) assessed per animal.

Maximum-intensity projections were generated from each Z-stack and analyzed in ImageJ. Images were spatially calibrated and immunoreactive cells were manually counted using the multipoint tool. Cells were scored as GFAP- or IBA1-positive only when immunoreactivity was associated with a clearly identifiable cell body. Quantification was performed by an experimenter blinded to experimental group. Counts were averaged across fields to obtain one value per mouse and, where indicated, normalized to the mean of the corresponding control group.

### RNA extraction and purification

Total RNA was extracted from hippocampal tissue collected from 6-month-old mice using TRIzol reagent (Thermo Fisher 15596018) according to the manufacture’s protocol. GlycoBlue Coprecipitant (Thermo Fisher AM9516) was added to facilitate visualization of the RNA pellet. Pellets were briefly air-dried, resuspended in 50 μL RNase-free water, and incubated at 55–60°C for 10–15 min. RNA was treated with DNase I (RNase-free; New England Biolabs M0303S) and then purified using the RNA Clean & Concentrator-25 kit (Zymo Research R1017). Purified RNA was eluted in 50 μL DNase/RNase-free water. RNA concentration and purity were initially assessed using a NanoDrop spectrophotometer.

### Bulk RNA-seq

Purified hippocampal total RNA was submitted to GENEWIZ/Azenta Life Sciences for sample quality control, library preparation, and sequencing. Poly(A)-selected RNA-sequencing libraries were prepared and sequenced on an Illumina platform using 150-bp paired-end reads, with a target output of approximately 30 million reads per sample. The provider specified that at least 85% of bases would have a Phred quality score of Q30 or greater. Raw sequencing data were returned as FASTQ files for downstream analysis.

### RNA-seq analysis

Raw FASTQ files were transferred by secure file transfer protocol and processed using command-line tools. Read quality was assessed using FastQC (v0.12.0), and adapter removal and quality trimming were performed using fastp (v0.23.4). Trimmed paired-end reads were aligned using two-pass STAR alignment (v2.7.11a) to a custom reference. The reference stemmed from the *Mus musculus* GRCm39 primary assembly and Ensembl release 112 annotation (Mus_musculus.GRCm39.dna_sm.primary_assembly.fa, Mus_musculus.GRCm39.112.chr.gtf). Sequences and annotations corresponding to all AAV constructs used in the study were appended to the mouse reference before STAR index generation. Gene-level read-count matrices were generated from the aligned reads using featureCounts from Subread (v2.0.6) with the combined mouse and AAV annotation.

Gene-level counts and sample metadata were imported into R (v4.3.1), and count normalization and differential-expression analysis were performed using DESeq2 (v1.40.2). Ensembl identifiers were stripped of version suffixes and annotated with mouse gene symbols, descriptions, and Entrez identifiers where available. AAV treatment was modeled as a factor using the design formula ∼ AAV, with the control AAV group specified as the reference level. Pairwise contrasts compared the RAN-competent CGG, CGG RNA with reduced FMRpolyG production, and Scrambled FMRpolyG groups with the control AAV group. Multiple-testing correction was performed using the Benjamini–Hochberg method. Differentially expressed genes were defined as genes with an adjusted *p* value <0.05 and an absolute log2 fold change ≥1. DESeq2-normalized counts were used for visualization and downstream analyses.

### Viral gene expression quantification

AAV-derived transcript abundance was quantified from STAR-aligned BAM files using the custom mouse–AAV reference described above. Because the AAV constructs shared extensive sequence homology, all construct sequences were included simultaneously as separate reference contigs. For each sample, alignments assigned to all AAV-derived contigs were summed to obtain a composite measure of AAV-derived transcript abundance. The summed AAV-aligned read count was normalized to the total number of uniquely mapped reads reported in the corresponding STAR Log.final.out file and expressed as AAV-derived reads per million uniquely mapped reads (AAV RPM):

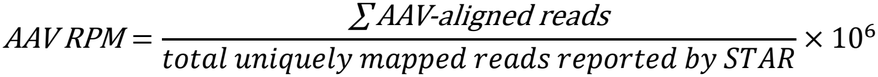

Summing across all AAV reference contigs reduced potential construct-assignment bias arising from their shared sequences. AAV alignments were also visually inspected using Integrative Genomics Viewer (IGV; v2.8.9).

### Gene ontology enrichment analysis

Gene Ontology (GO) overrepresentation analysis was performed in R (v4.3.1) using clusterProfiler (v4.8.3) and org.Mm.eg.db (v3.17.0). Differentially expressed genes were defined in the upstream DESeq2 analysis as having a Benjamini–Hochberg-adjusted *p*value < 0.05 and an absolute log2 fold change ≥1. Upregulated and downregulated genes were analyzed separately. Ensembl identifiers were mapped to Entrez identifiers, retaining all valid one-to-many mappings. The background universe consisted of genes with a nonmissing DESeq2 p-value and at least one valid Entrez identifier. Overrepresentation analysis was performed using enrichGO across the Biological Process, Cellular Component, and Molecular Function ontologies, with Benjamini–Hochberg correction for multiple testing. Complete enrichment results were retained initially and GO terms with an adjusted *p*value < 0.05 were considered significant. For focused visualization, significant terms containing predefined exclusion keywords were removed. The remaining terms were ranked by adjusted p-value, raw p-value, gene count, and term description, in that order, and the top 15 terms were selected separately for upregulated and downregulated genes. Unfiltered significant enrichment results were retained alongside the keyword-filtered results.

### Cell culture and studies

HEK293T cells were purchased from American Type Culture Collection (ATCC) and cultured in in DMEM with high glucose (Cytiva SH30022F). MEFs were provided by Randal Kaufman (Sanford Burnham Prebys Medical Discovery Institute) and cultured in RPMI (Cytiva SH30027FS). Both cell types were supplemented with 10% FBS (Corning MT35015CV) and 1% penicillin-streptomycin (Thermo Fisher 15140122). Cells were maintained at 37°C, 5% CO2.

Transfections were done as previously documented (*26*). In brief, MEFs were seeded at 2.5 × 10^4^ cells/well and transfected with 2:1 JetPrime (VWR 89129-922). HEK293Ts were seeded at 1 × 10^5^ cells/ml and transfected 3:1 FuGene (Promega E2311). Transfections were done 24 h post seeding and for a duration of 24 h. Cells were then either fixed in 4% PFA for immunocytochemistry (ICC) or harvested to be used for western blot or luciferase assays.

### Reporters

The +1CGG reporter used for stress granule (SG) quantification in the kinase knock out (KO) MEFs has been previously published (*22*, *23*, *26*, *66*). For SG quantification in HEK293T cells comparing +1CGG, Stop-CGG, and GGN plasmids, a pLentilox (pLL) RSV2 dsRed backbone was used obtained from the Vector core at the University of Michigan. AUG nanoluc from the pcDNA, was cut out using PmeI and ApaI. This piece was straight ligated into into pLL by opening up pLL with SmaI and ApaI. Repeats were extracted using ApaI and BamHI for both vectors. The pcDNA +1CGG reporter and AUG repoter were also used for luciferase assays in both MEFs and HEK293Ts. VAI insertion piece was cut from pMT2 vector using HpaI and PciI restriction enzymes. pMT2 vector was obtained from Paul Anderson at Brigham and Women’s Hospital Harvard. After PCR amplification of VAI, the fragment was ligated into +1CGG and AUG-NL pcDNAs were digested with StuI and PciI.

### Stress granule visualization and quantification

The following antibodies were used for ICC: 1:250 Flag M2 (rabbit, 2368S Cell Signaling Technology), 1:250 G3BP (mouse, BD Biosciences 611126). Alexa Fluor-conjugated secondary antibodies were diluted 1:500 (G3BP – 488, dsRED – 555, FLAG – 647; Thermo Fisher). Primaries diluted in 2% RNAse free Bovine Serum Albumin (BSA).

Cells were washed with PBS-MC, fixed in 4% PFA, and then washed again with PBS-MC. Cells were then permeabilized in PBS-MCTx and then blocked in 2% RNAse free BSA. Cells were incubated in primary antibodies overnight at 4°C or for 1 h at room temperature (RT). The remaining steps were done at RT including washes with PBS-MC and secondary antibody incubation covered from light. ProLong Gold with DAPI was then applied.

Quantification of stress granules (SG) was done as described (*27*). Briefly, images were acquired as three-channel fields corresponding to FLAG, G3BP1, and DAPI in MEFs, and four channels for HEK293Ts to account for dsRED. Channel display thresholds were set uniformly within each experiment. FLAG and/or dsRED (marker for transfection) thresholds were set using mock-transfected controls to minimize background signal, and G3BP1 thresholds were set to reduce diffuse signal while preserving discrete G3BP1-positive puncta. For each image, the total number of cells came from the transfection marker, and we manually counted the total number cells containing G3BP1-positive puncta were manually counted. Mitotic cells were excluded from analysis.

### Western blot

Protein quantification was done in HEK293Ts transfected with the pLL +1CGG, Stop-CGG, and GGN plasmids. The following primary antibodies were used for western blot: PKR (rabbit, Abcam ab32506), p-PKR (rabbit, Abcam ab32036), eIF2α (rabbit, Cell Signaling Technology 9722s), p-eIF2α (rabbit, Cell Signaling Technology MA5-15133) and tubulin (mouse, Developmental Studies Hybridoma Bank E7). All primary antibodies were diluted 1:1000. Secondary HRP antibodies (Jackson ImmunoResearch 112-035-003 or 115-035-146) were diluted to 1:5000 except for use with p-eIF2α, which was diluted to 1:500. Proteins were separated using SDS-PAGE and transferred to PVDF membrane.

### Luciferase assays

Luciferase assays were done 24 hours post transfection as described previously (*22*, *26*, *67*). MEFs with and without PKR were transfected with the +1CGG and AUG pcDNA plasmids. HEK293Ts were transfected with the prior mentioned pcDNA plasmids and their VAI variants. Luminescence was measured using a GloMax 96 Microplate Luminometer (Promega) with firefly luciferase signal to measure background fluorescence.

### Statistical analysis

Statistical analyses were performed using GraphPad Prism and R/R studio. Data are presented as mean ± SEM unless otherwise indicated. Statistical tests were selected based on experimental design and are indicated in the corresponding figure legends. Comparisons between two groups were performed using unpaired Welch’s t tests unless otherwise specified. For comparisons among more than two groups, ordinary one-way ANOVA with Tukey’s multiple-comparisons test or Brown-Forsythe and Welch ANOVA with Dunnett’s T3 multiple-comparisons test was used, as appropriate. Paired t tests were used for paired experimental comparisons. All tests were two-tailed unless otherwise indicated in the figure legends. For mouse studies, outliers were identified using GraphPad Prism’s default ROUT method and were not manually altered. For RNA-seq and gene ontology analyses, adjusted p-values were used to account for multiple testing. Statistical significance was defined as p < 0.05. Significance annotations are reported as ns, not significant; *p < 0.05; **p < 0.01; ***p < 0.001; and ****p < 0.0001.

## Data availability

Raw and processed RNA-seq data have been deposited in NCBI GEO, awaiting accession number assignment. Additional data are available from the corresponding author upon reasonable request.

## Study approval

All animal procedures were reviewed and approved by the University of Michigan Institutional Animal Care and Use Committee (IACUC) and were conducted in accordance with NIH guidelines for the care and use of laboratory animals

## Author contributions

`o` Designing research studies: SJG, MRG, PKT
`o` Conducting experiments: SJG, MRG, NNB, AK, SO, DD, RK
`o` Acquiring data: SJG, MRG, NNB, AK, SO, DD, RK
`o` Analyzing the data: SJG, MRG, NNB, AK, SO, DD, RK
`o` Writing the manuscript: SJG, PKT, MRG, AK

• *Multiple contributions may be listed for a single individual, and more than one author may be associated with a single contribution*.

## Funding support

This work was supported by grants from the National Institutes of Health [grant numbers R01NS086810, R01NS099280, and P50HD104463 to P.K.T. D.D. was supported by the National Fragile X Foundation. This work is the result of NIH funding, in whole or in part, and is subject to the NIH Public Access Policy. Through acceptance of this federal funding, the NIH has been given a right to make the work publicly available in PubMed Central.

## Acknowledgments

PKR KO mice (*44*) were originally provided to us by Kathy Spindler (U Michigan) via Dr. Robert Silverman (Cleveland Clinic). Dr. Spindler who also provided useful background on PKR and stress pathways. Rosey D. Sung and Hannah McKay provided technical support for the project.

---

**Supplemental Figure 1.**
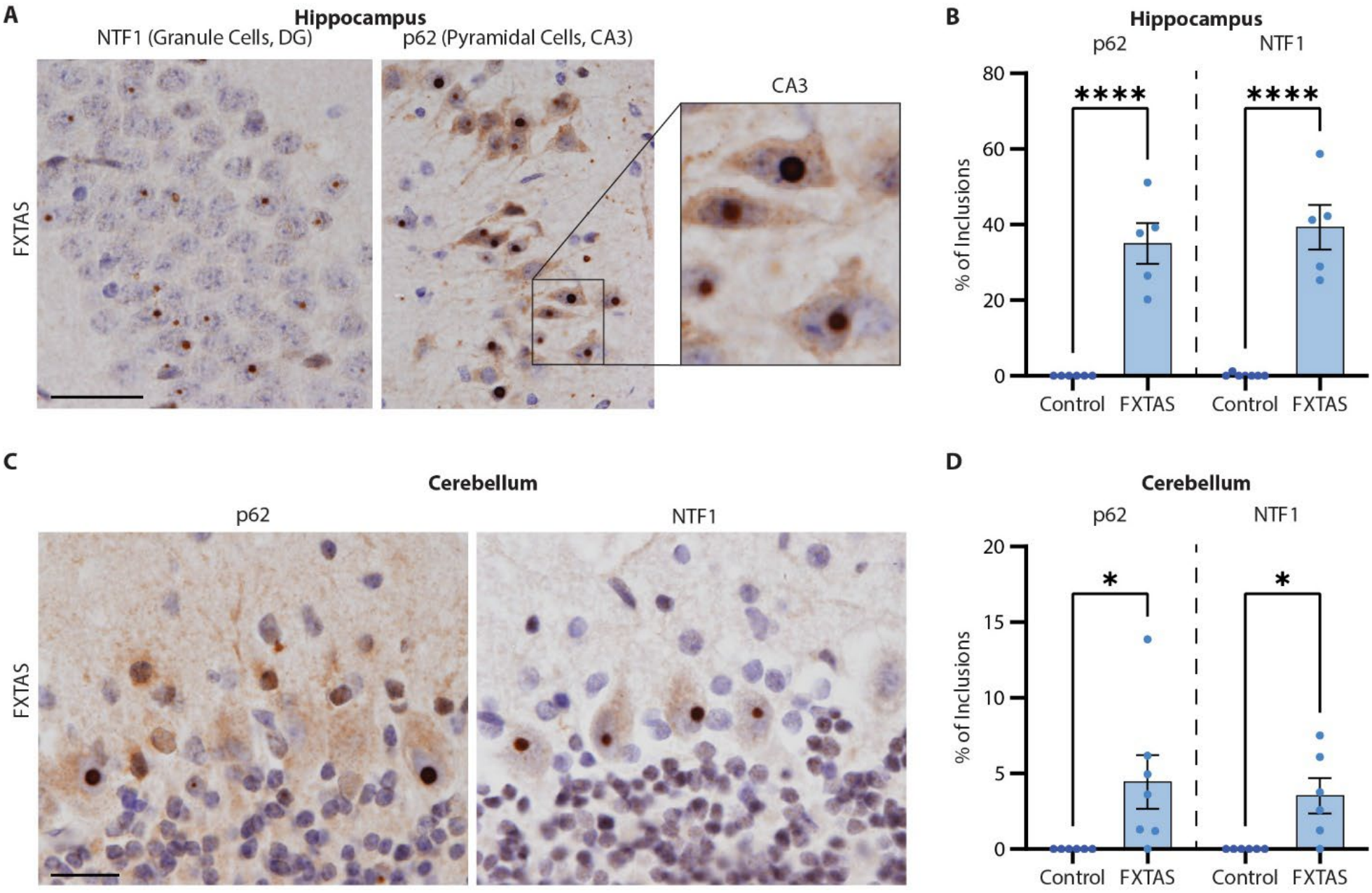
Inclusions in hippocampus and cerebellum of FXTAS mice. **(A)** Representative immunohistochemistry and quantification of p62- and NTF1-positive inclusions in hippocampus at 6 months of age. Scale bar, 40 μm. **(B)** Quantification. p62: Control, n = 6; FXTAS, n = 5. NTF1: Control, n = 7; FXTAS, n = 5. Statistical analysis was performed using unpaired Welch’s t test. p62: p = 0.0029; NTF1: p = 0.0026. **(C)** Representative immunohistochemistry and quantification of p62- and NTF1-positive inclusions in cerebellum at 6 months of age. Scale bar, 20 μm. **(D)** p62: Control, n = 6; FXTAS, n = 7. NTF1: Control, n = 6; FXTAS, n = 6. Statistical analysis was performed using unpaired Welch’s t test. p62: p = 0.0467; NTF1: p = 0.0297. Data are presented as mean ± SEM. Each point represents one biological replicate. *p < 0.05, **p < 0.01.

**Supplemental Figure 2.**
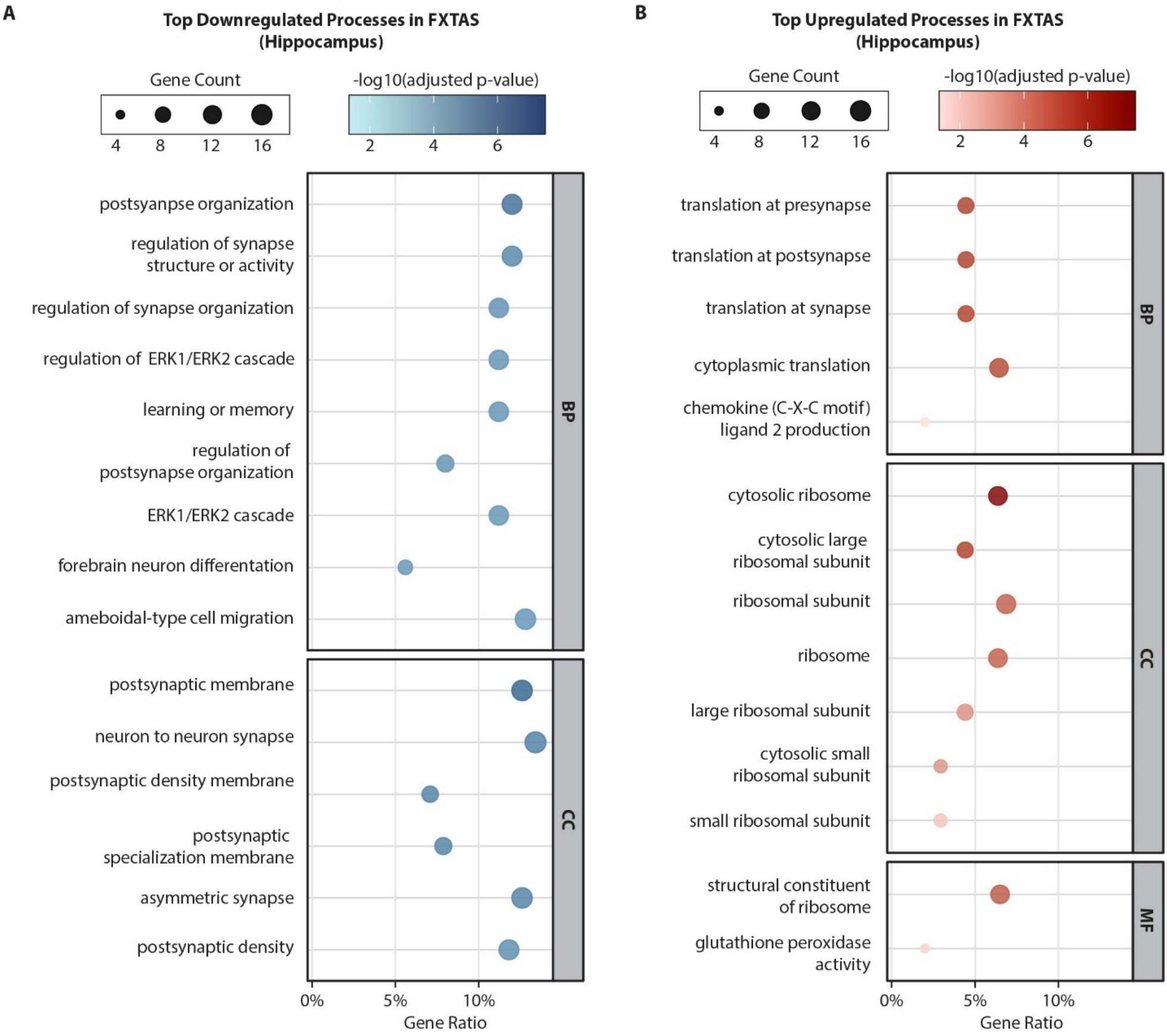
Gene Ontology enrichment reveals synaptic downregulation and translational machinery upregulation in FXTAS hippocampus. (A-B) Dot plot of selected Gene Ontology (GO) terms enriched among genes in the hippocampus of 6-month-old FXTAS mice compared with controls. Terms are grouped by biological process (BP), cellular component (CC), and molecular function (MF). Dot size indicates gene count, dot color indicates −log10(adjusted *p*-value), and the horizontal axis indicates the gene ratio. Significance defined as adjusted *p* < 0.05. **(A)** Downregulated processes. **(B)** Upregulated processes.

**Supplemental Figure 3.**
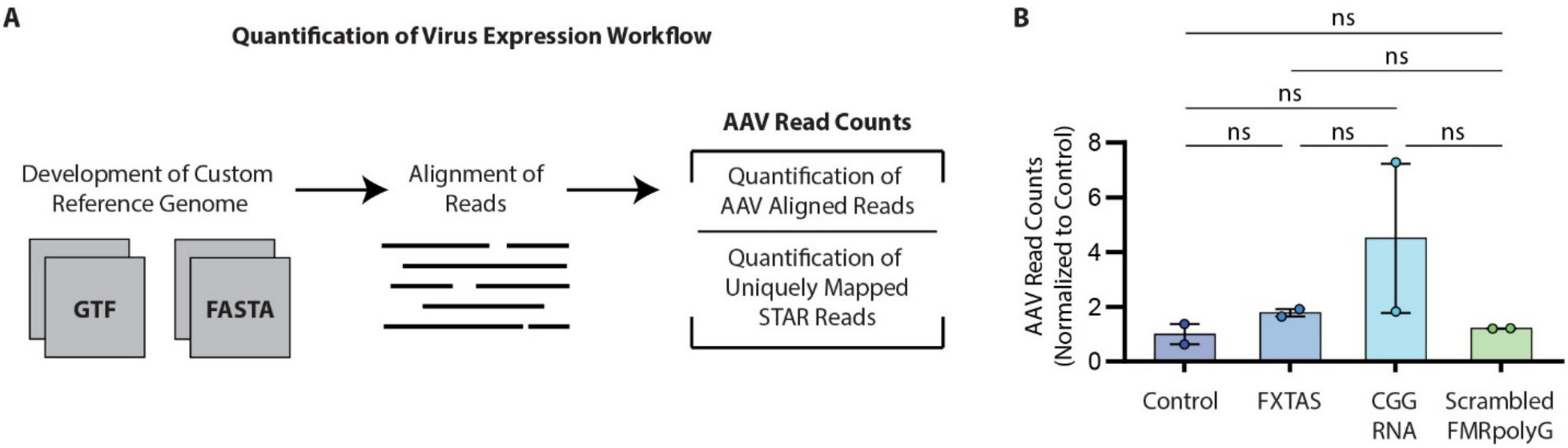
Viral transgene expression does not explain phenotype differences. **(A)** Workflow for quantifying AAV-derived reads from RNA-seq data. A custom reference genome was generated using GTF and FASTA files containing the AAV transgene sequence. Sequencing reads were aligned to the custom reference, and AAV read counts were quantified as viral reads normalized to uniquely mapped total reads. **(B)** Quantification of AAV read counts in hippocampal RNA-seq datasets from Control, FXTAS, CGG RNA, and Scrambled FMRpolyG mice, normalized to Control. n = 2/group. Control vs. FXTAS, p = 0.5823; Control vs. CGG RNA, p = 0.7677; Control vs. Scrambled FMRpolyG, p = 0.9751; FXTAS vs. CGG RNA, p = 0.8570; FXTAS vs. Scrambled FMRpolyG, p = 0.3010; CGG RNA vs. Scrambled FMRpolyG, p = 0.7883. Statistical analysis was performed using Brown–Forsythe and Welch ANOVA with Dunnett’s T3 multiple comparisons test. Data are presented as mean ± SEM. Each point represents one biological replicate. ns, not significant.

**Supplemental Figure 4.**
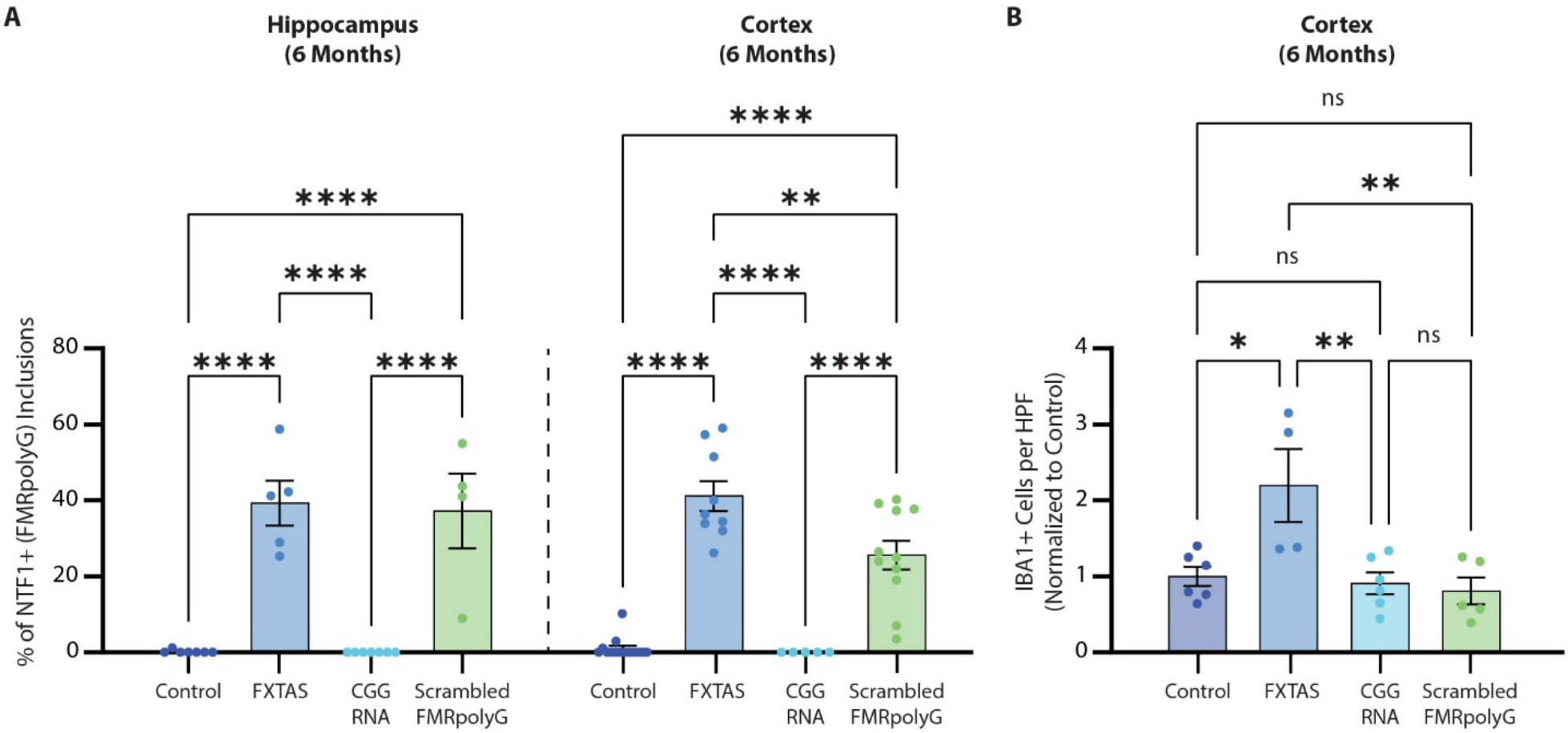
Quantification of NTF1-positive inclusions and cortical IBA1-positive cells in CGG RNA and Scrambled FMRpolyG mice. **(A)** Quantification of NTF1 (FMRpolyG)-positive inclusions in hippocampus and cortex at 6 months of age. Hippocampus: Control, n = 7; FXTAS, n = 5; CGG RNA, n = 7; Scrambled FMRpolyG, n = 4. Cortex: Control, n = 11; FXTAS, n = 9; CGG RNA, n = 5; Scrambled FMRpolyG, n = 11. Hippocampus: Control vs. FXTAS, p < 0.0001; Control vs. CGG RNA, p > 0.9999; Control vs. Scrambled FMRpolyG, p < 0.0001; FXTAS vs. CGG RNA, p < 0.0001; FXTAS vs. Scrambled FMRpolyG, p = 0.9887; CGG RNA vs. Scrambled FMRpolyG, p < 0.0001. Cortex: Control vs. FXTAS, p < 0.0001; Control vs. CGG RNA, p > 0.9999; Control vs. Scrambled FMRpolyG, p < 0.0001; FXTAS vs. CGG RNA, p < 0.0001; FXTAS vs. Scrambled FMRpolyG, p = 0.0034; CGG RNA vs. Scrambled FMRpolyG, p < 0.0001. **(B)** Quantification of IBA1-positive cells per high-power field in cortex at 6 months of age, normalized to control. Control, n = 6; FXTAS, n = 4; CGG RNA, n = 6; Scrambled FMRpolyG, n = 5. Control vs. FXTAS, p = 0.0102; Control vs. CGG RNA, p = 0.9899; Control vs. Scrambled FMRpolyG, p = 0.9239; FXTAS vs. CGG RNA, p = 0.0057; FXTAS vs. Scrambled FMRpolyG, p = 0.0042; CGG RNA vs. Scrambled FMRpolyG, p = 0.9870. Statistical analysis was performed using ordinary one-way ANOVA with Tukey’s multiple comparisons test. Data are presented as mean ± SEM. Each point represents one biological replicate. ns, not significant; *p < 0.05, **p < 0.01, ***p < 0.001, ****p < 0.0001.

**Supplemental Figure 5.**
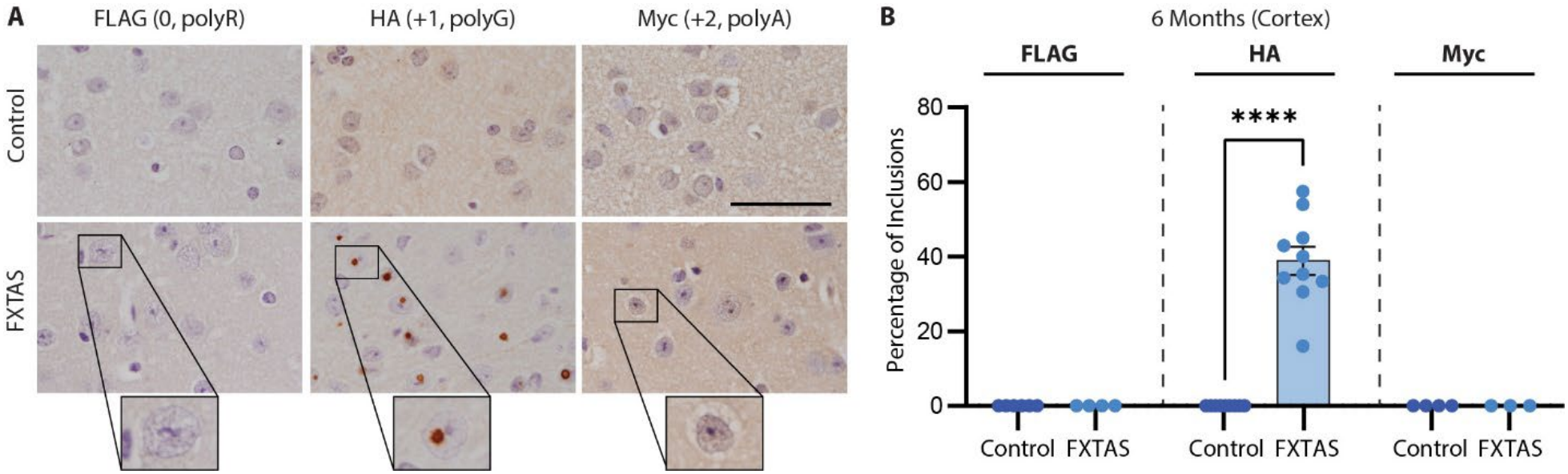
FXTAS mice do not have polyA or polyR inclusions. **(A)** Representative cortical immunohistochemistry for epitope tags encoded in the three potential reading frames of the FXTAS AAV construct. Scale bar, 40 μm. **(B)** Quantification of FLAG-, HA-, and Myc-positive inclusions in cortex of Control and FXTAS AAV-injected mice at 6 months of age. FLAG: Control, n = 6; FXTAS, n = 4. HA: Control, n = 9; FXTAS, n = 10. Myc: Control, n = 4; FXTAS, n = 3. HA; p < 0.0001. FLAG-positive inclusions were negligible, and Myc-positive inclusions were not detected. Statistical analysis was performed using two-tailed unpaired Welch’s t test/Data are presented as mean ± SEM. Each point represents one biological replicate. ****p < 0.0001.

**Supplemental Figure 6.**
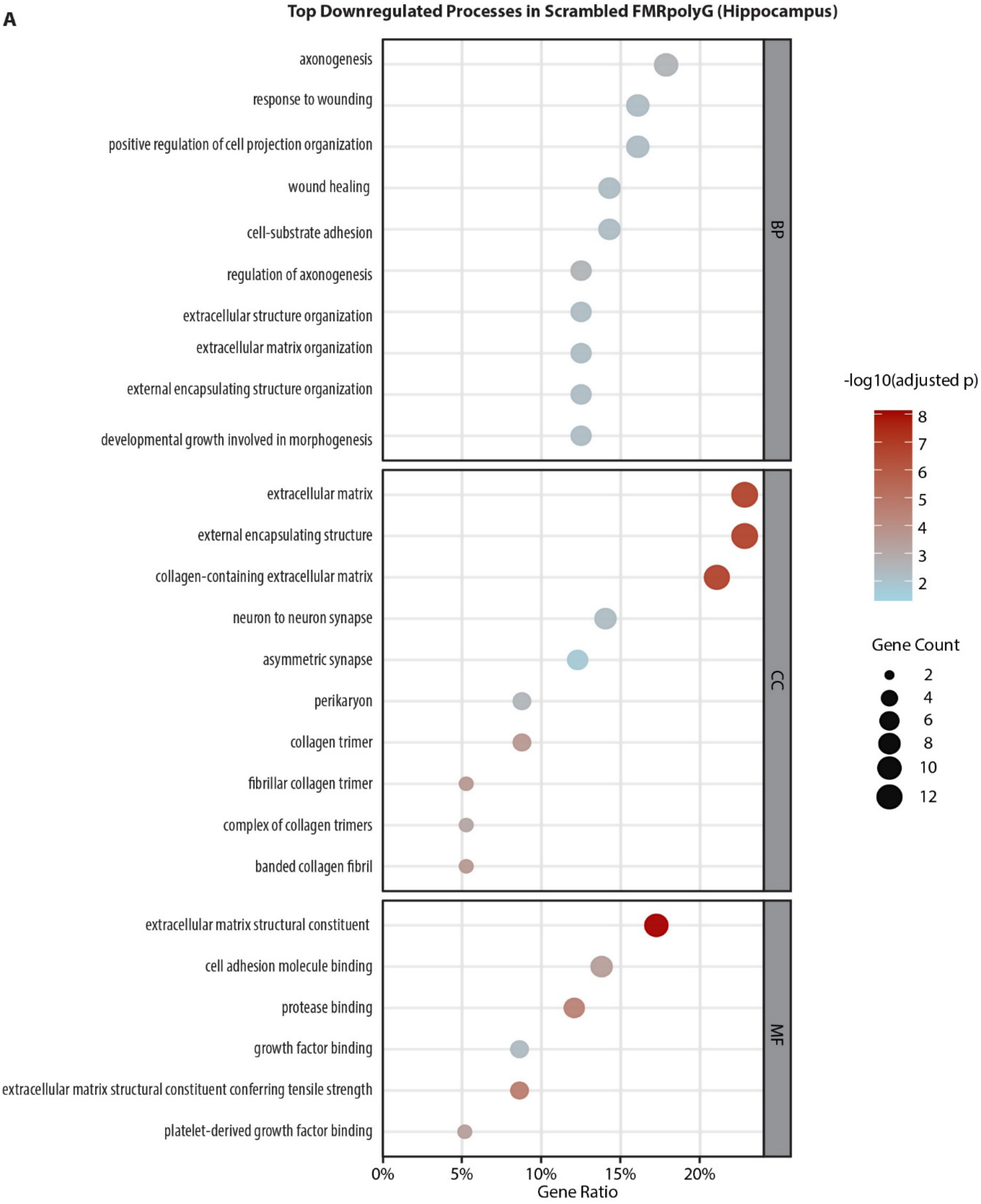
Downregulated term in Scrmabled FMRpolyG mice. Dot plot of selected Gene Ontology (GO) dowregulated terms enriched among genes in the hippocampus of 6-month-old Scrambled FMRpolyG mice compared with controls. Terms are grouped by biological process (BP), cellular component (CC), and molecular function (MF). Dot size indicates gene count, dot color indicates −log10(adjusted *p*-value), and the horizontal axis indicates the gene ratio. Significance defined as adjusted *p* < 0.05.

**Supplemental Figure 7.**
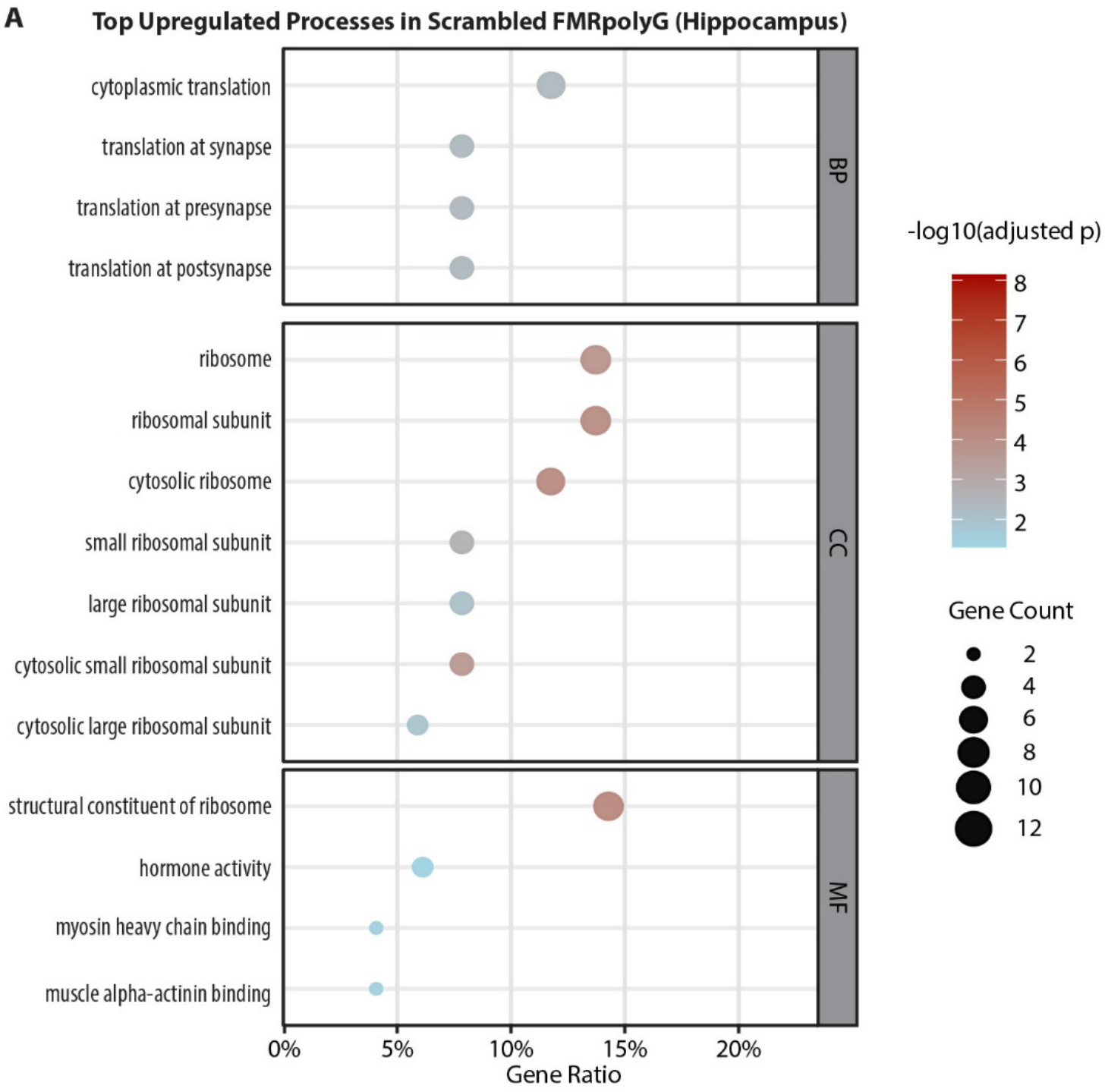
Upregulated terms in Scrambled FMRpolyG mice. Dot plot of selected Gene Ontology (GO) upregulated terms enriched among genes in the hippocampus of 6-month-old Scrambled FMRpolyG mice compared with controls. Terms are grouped by biological process (BP), cellular component (CC), and molecular function (MF). Dot size indicates gene count, dot color indicates −log10(adjusted *p*-value), and the horizontal axis indicates the gene ratio. Significance defined as adjusted *p* < 0.05.

**Supplemental Figure 8.**
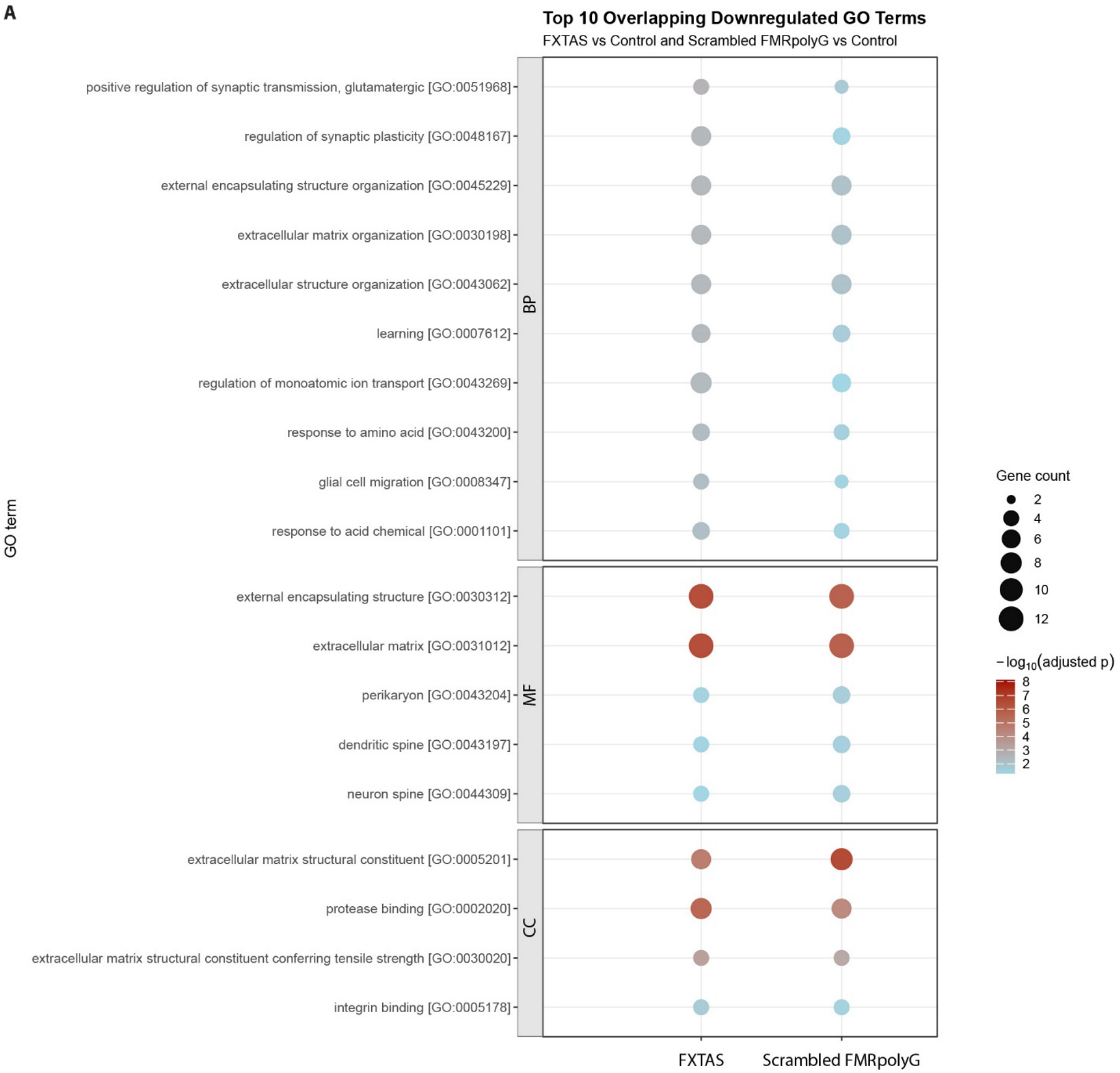
Comparison of downregulated terms of FXTAS and Scrambled FMRpolyG compared to Control. Dot plot of selected Gene Ontology (GO) downregulated terms enriched among genes in the hippocampus of 6-month-old Scrambled FMRpolyG and FXTAS mice compared with controls. Terms are grouped by biological process (BP), cellular component (CC), and molecular function (MF). Dot size indicates gene count, dot color indicates −log10(adjusted *p*-value). Significance defined as adjusted *p* < 0.05.

**Supplemental Figure 9.**
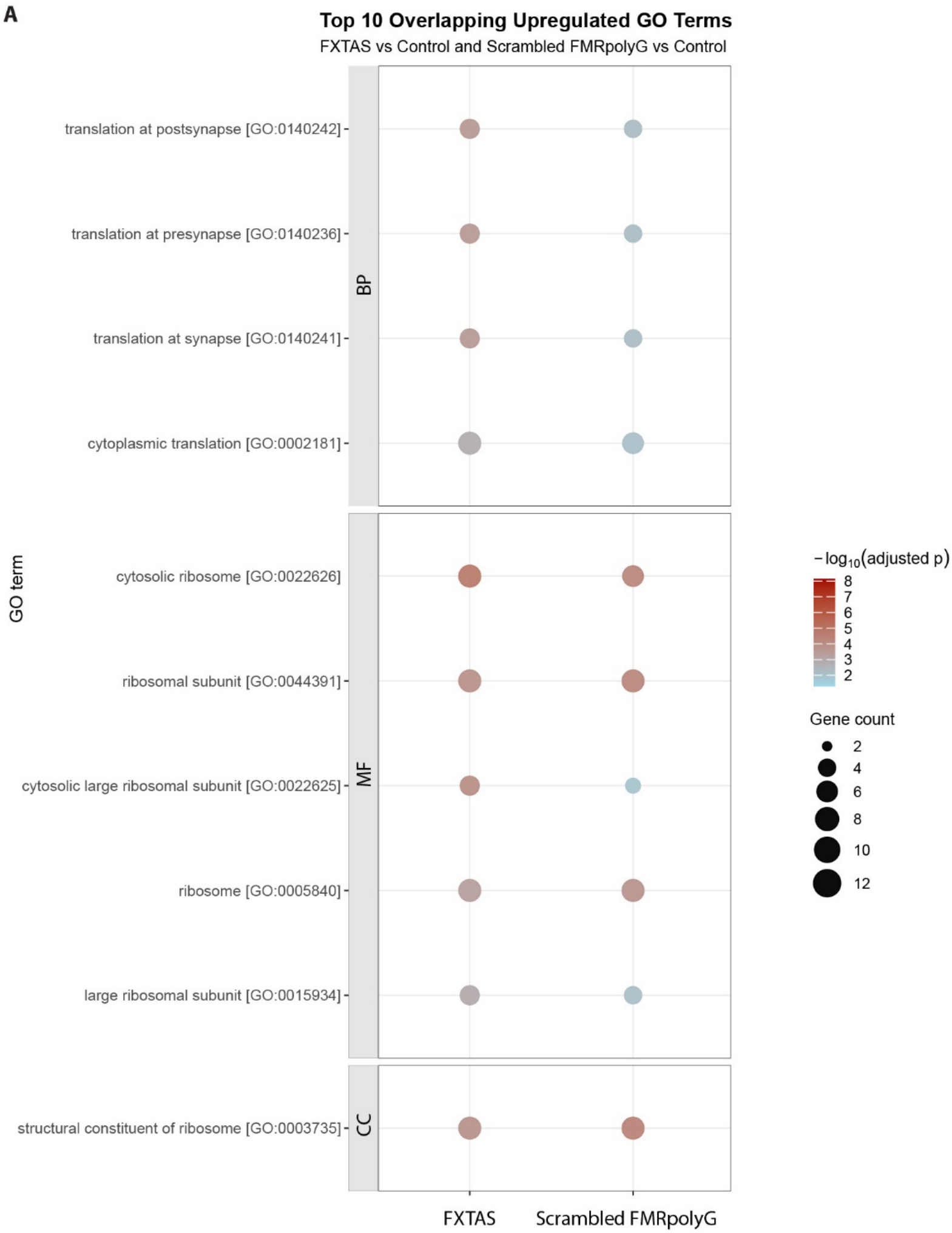
Comparison of upregulated terms of FXTAS and Scrambled FMRpolyG compared to Control. Dot plot of selected Gene Ontology (GO) upregulated terms enriched among genes in the hippocampus of 6-month-old Scrambled FMRpolyG and FXTAS mice compared with controls. Terms are grouped by biological process (BP), cellular component (CC), and molecular function (MF). Dot size indicates gene count, dot color indicates −log10(adjusted *p*-value). Significance defined as adjusted *p* < 0.05.

**Supplemental Figure 10.**
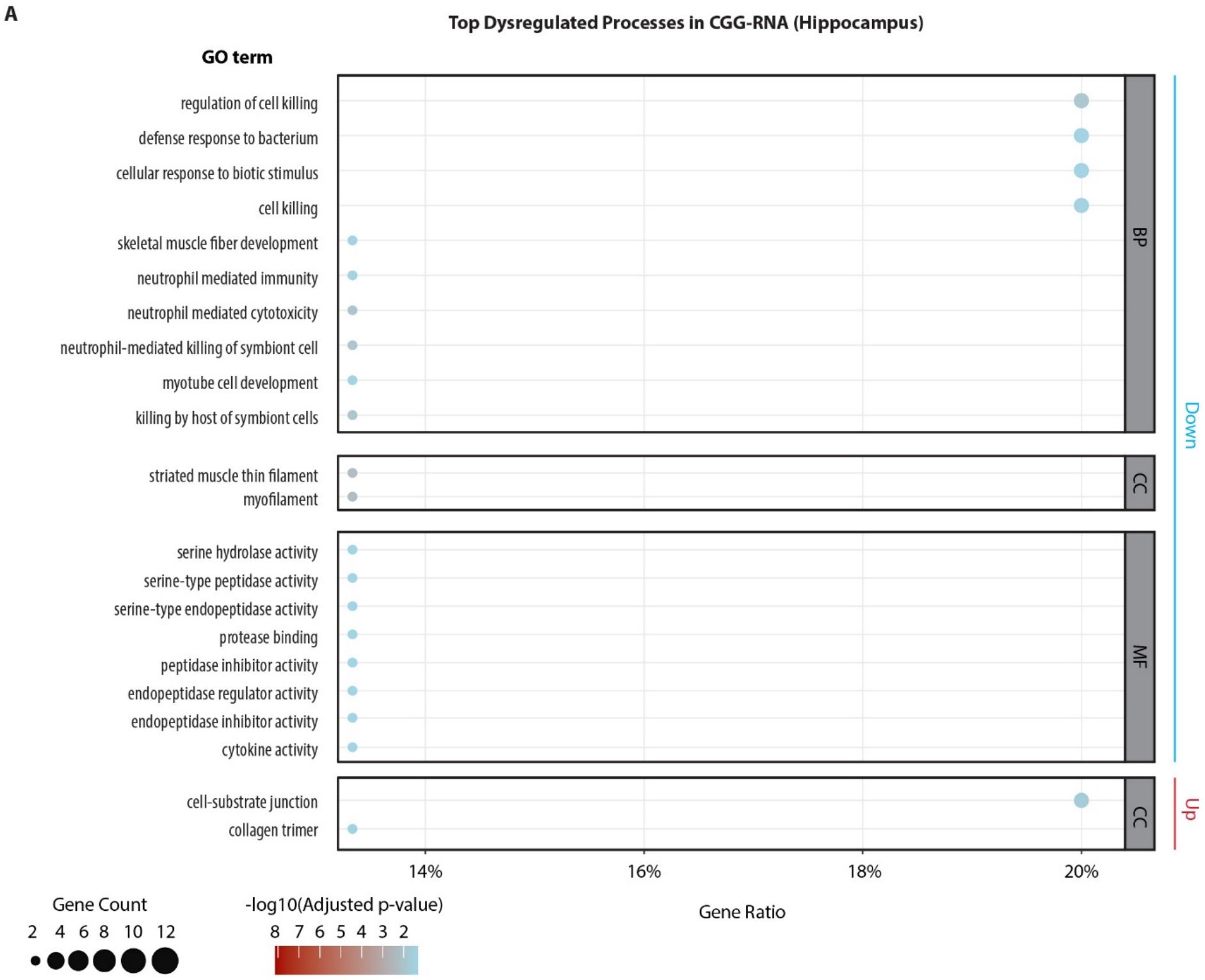
Dysregulated go-terms in CGG RNA mice compared to Controls. Dot plot of selected Gene Ontology (GO) terms enriched among genes in the hippocampus of 6-month-old CGG RNA mice compared with controls. Down regulated in blue and upregulated in red. Terms are grouped by biological process (BP), cellular component (CC), and molecular function (MF). Dot size indicates gene count, dot color indicates −log10(adjusted *p*-value), and the horizontal axis indicates the gene ratio. Significance defined as adjusted *p* < 0.05.

**Supplemental Figure 11.**
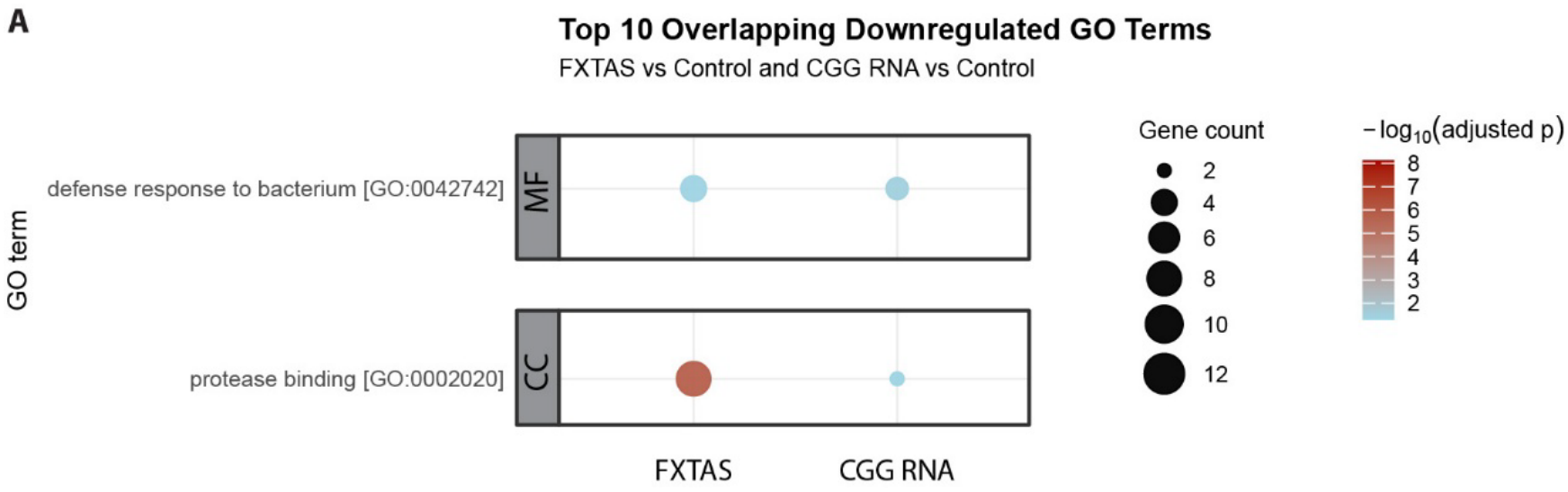
Overlap of dysregulated terms between FXTAS and CGG RNA mice compared to control. Dot plot of selected Gene Ontology (GO) downregulated terms enriched among genes in the hippocampus of 6-month-old CGG RNA and FXTAS mice compared with controls. Terms are grouped cellular component (CC) and and molecular function (MF). Dot size indicates gene count, dot color indicates −log10(adjusted *p*-value). Only downregulated terms overlapped. Significance defined as adjusted *p* < 0.05.

## Notes

### Competing Interest Statement

The authors have declared no competing interest.

